# Phased population learning maps context-dependent regulatory effects

**DOI:** 10.64898/2026.12.14.773761

**Authors:** Lei Wei, Chenghao Zhai, Xin Su, Rongrong Liu, Zhuoxin Hao, Qiuyi Li, Ying Guo, Yucheng Guo, Xiaoning Zhu, Ruitao Tian, Xinmin Wen, Liuhuan Chen, Ce Wang, Linlin Zhang, Xinyue Sun, Hanyu Wu, Bingjie Li, Dailu Guan, Yaofeng Zhao, Haiguang Liu, Qirong Yang, Xiaomei Wang, Tao Qin, Lingzhao Fang, Yuzhe Wang, Xiaoxiang Hu

**Author notes:** Corresponding authors: Prof. Yuzhe Wang, State Key Laboratory of Animal Biotech Breeding, College of Biological Sciences, China Agricultural University, Beijing, 100193, China, Prof. Xiaoxiang Hu, State Key Laboratory of Animal Biotech Breeding, College of Biological Sciences, China Agricultural University, Beijing, 100193, China, Prof. Lingzhao Fang, Center for Quantitative Genetics and Genomics (QGG), Aarhus University, Aarhus 8000, Denmark. These authors contributed equally to this work (Lei Wei, Chenghao Zhai, Xin Su, Rongrong Liu, Zhuoxin Hao).

## Abstract

Genetic variants are commonly assigned a single regulatory effect, although they are inherited within phased haplotypes and may act differently across genetic backgrounds. Sequence models learn regulatory grammar from DNA, whereas population models estimate average allelic effects, but their integration across phased genomes remains limited. Here we show that learning phased population genomes can resolve background-dependent cis-regulatory effects. ZooGenome first learns evolutionary sequence context across 1,011 species and then learns species-specific dependencies among phased genotypes. Controlled comparisons showed that sequence context, population pretraining and cohort adaptation contributed complementary information, particularly for genes with low cis heritability or weak marginal associations. Surrogate-based attribution prioritized less linkage-redundant variants supported by chromatin annotations and reporter assays. Across chicken and cattle, in silico allele substitutions identified target effects that varied across local haplotypes, and most evaluable target-background pairs showed concordant shifts in phased allele-specific expression. These analyses do not assign causality to individual background variants, but show that regulatory effects can be estimated as conditional properties of alleles within phased genomes. Population-scale diploid learning therefore provides a route from population-average variant scores to context-resolved regulatory maps.

## Introduction

Diploid genomes are inherited as pairs of haplotypes^1^, yet genomic function is still commonly interpreted against a single reference sequence^2^. This abstraction locates variants but omits the phased allelic combinations in which regulatory effects arise^3^. Population association studies reconnect genetic variation with molecular phenotypes, but linkage disequilibrium and marginal testing can obscure causal alleles and their dependence on neighbouring variants^4–6^. The central challenge is therefore not merely to score isolated variants or predict average expression, but to determine how allelic effects change across phased diploid genomes.

Deep sequence models now predict chromatin state, gene expression and variant effects directly from DNA across long genomic intervals^7–10^. Yet models trained primarily on reference genomes capture only a limited fraction of inter-individual expression variation and can mispredict the direction of allelic effects across individuals^11,12^. Conversely, expression quantitative trait locus (eQTL) mapping and transcriptome-wide association models learn from population variation, but generally represent local genetic architecture through marginal or additive allele-dosage effects without modelling sequence context^13,14^. Personal-genome fine-tuning begins to connect these views, but available genome–transcriptome cohorts remain limited in size and diversity, making it difficult to distinguish transferable regulatory relationships from cohort-specific associations^11,12,15,16^. A representational gap therefore remains between regulatory sequence context and population-specific phased diploid variation.

This gap is especially consequential in animal genomics. Vertebrates span deep evolutionary distances, while domesticated populations contain extensive haplotype diversity shaped by breeding and demographic history. Many species now have large genotype panels but relatively few individuals with matched molecular phenotypes^17–19^. At the same time, breed-structured populations, experimental crosses and access to trait-relevant tissues provide complementary opportunities to evaluate regulatory predictions across species and genetic backgrounds. Integrating cross-species sequence context with population-specific phased variation for individual-level prediction remains challenging.

Here we introduce ZooGenome, a two-stage framework that links cross-species sequence learning with species-specific diploid population learning. A sequence encoder learns evolutionary and regulatory context from 1,011 genomes, after which species-specific encoders learn phased genotype structure from population reference panels. The resulting representations are adapted for individual-level expression prediction and variant interpretation. Controlled comparisons show complementary contributions from sequence context, population pretraining and target-cohort adaptation. Across chicken and cattle, ZooGenome provides its largest gains over additive elastic-net models for genes with low cis heritability or weak marginal cis-eQTL signals. Model attributions prioritize less LD-redundant candidates with orthogonal support from association, chromatin annotation and reporter assays. Finally, genotype perturbations and phased allele-specific expression support the view that predicted regulatory effects can vary across haplotype and diploid backgrounds. Together, these findings support a view of cis-regulatory effects as conditional properties of alleles within phased diploid genomes rather than context-invariant scores.

## Results

### ZooGenome connects evolutionary sequence context with diploid population variation

Most genomic language models learn from reference sequences^20^, whereas prediction across individuals requires representations of allelic variation within populations. We therefore developed ZooGenome as a two-stage genomic foundation model that connects cross-species sequence context with population-scale diploid variation (**Fig. 1**). The first stage learns evolutionary sequence representations across species, whereas the second stage learns the organization of phased genetic variation within individual species.

**Figure 1.**
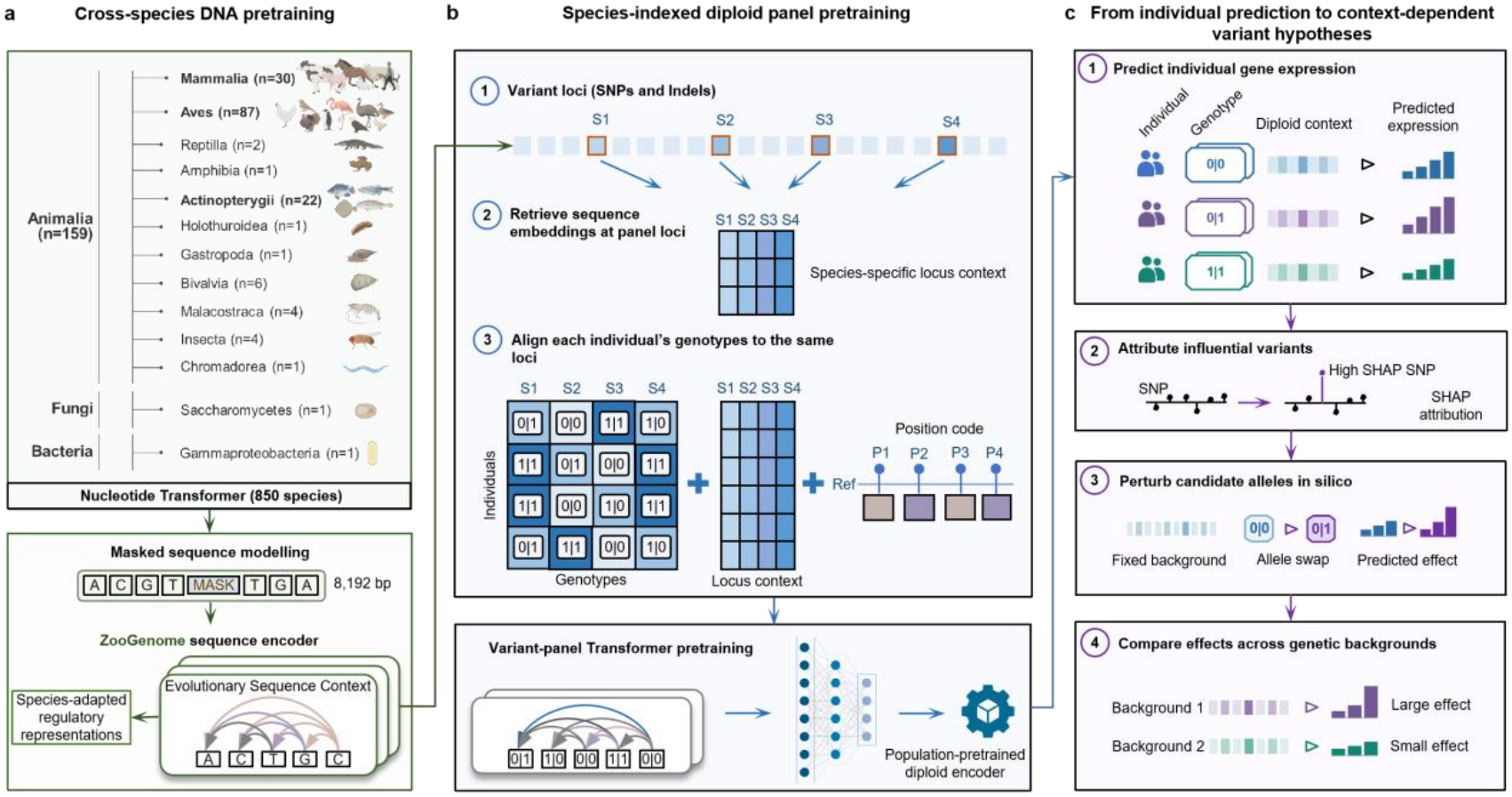
Overview of the ZooGenome two-stage foundation model framework for integrating evolutionary sequence context and diploid population genetic variation. a, Stage 1: Cross-species sequence pretraining. The ZooGenome sequence encoder was pretrained from scratch on masked sequences from 1,011 species. The model processes 8,192-bp sequence windows and their reverse complements, using multi-kernel local encoding, variable-length sliding attention and gated reverse-complement integration to capture local motifs, long-range context and strand-aware genomic features. **b,** Stage 2: Species-specific diploid panel pretraining. Phased variant sites are ordered along the reference genome. Sequence embeddings for each locus are retrieved from the stage-1 encoder. Individual genomes are encoded as ordered sequences of phased diploid genotypes (0|0, 0|1, 1|0, 1|1) paired with locus context embeddings. The model is trained with a masked-genotype recovery objective to learn linkage and allelic dependencies within populations. Separate diploid encoders were built for each study species. **c,** Downstream analytical pipeline. The integrated representations enable individual-level gene expression prediction, feature attribution to pinpoint candidate variants, in silico allele perturbation under fixed genetic backgrounds, and comparison of variant effects across distinct genetic backgrounds to identify context-dependent genetic effects.

In the first stage, we pretrained the ZooGenome sequence encoder from scratch using single-nucleotide tokens and a masked-sequence objective. The corpus comprised 1,011 species, including 850 represented in the Nucleotide Transformer pretraining corpus^21^(**Fig. 1a**). The corpus increased the representation of mammals, birds and fishes while retaining broad phylogenetic coverage across other animal lineages, fungi and microorganisms (**Supplementary Table 1**). The model processed 8,192-bp sequence windows together with their reverse complements. Multi-kernel local encoding, sliding attention windows spanning 128 to 8,192 nucleotides, and gated reverse-complement integration enabled the encoder to combine local sequence patterns with longer-range and strand-aware context (**Extended Data Fig. 1a-d and Supplementary Table 2**).

In the second stage, we pretrained species-specific diploid panel encoders using population-scale genotype panels from agricultural animals (**Fig. 1b and Supplementary Table 3**). Panel pretraining was performed independently for each species. Polymorphic loci were ordered along the reference genome, and the sequence-context embedding corresponding to each locus was retrieved from the first-stage encoder. Individual genomes were represented as ordered sequences of phased diploid genotype states, comprising 0|0, 0|1, 1|0 and 1|1, together with their locus-specific sequence context and locus-order encoding. During pretraining, a subset of genotype tokens was masked and recovered from the surrounding phased genotypes and their matched sequence contexts. This masked-genotype recovery objective allowed the model to learn dependencies among variants within each population. We implemented diploid panel encoders containing 40 million, 170 million and 470 million parameters (**Extended Data Fig. 1e and Supplementary Table 4**). Given the limited performance gains from scaling to 470 million parameters in controlled comparisons, we used the 40-million-parameter encoder for all subsequent analyses (**Supplementary Fig. 1**).

The resulting representations supported a progression from individual-level prediction to variant interpretation (**Fig. 1c**). Task-specific models first used the population-pretrained representations to predict individual gene expression. Feature attribution was then used to identify variants contributing to each prediction, followed by in silico allele perturbation under a fixed genetic background. Repeating the same perturbation across individuals enabled comparison of predicted variant effects across genetic backgrounds. Together, the two pretraining stages assigned complementary roles to evolutionary and population information. The sequence encoder learned genomic context across species, whereas the diploid panel encoders learned within-species patterns of phased variation. Their integration established a common framework for individual-level prediction, variant prioritization and analysis of genetically context-dependent effects.

### The ZooGenome sequence encoder captures transferable regulatory and variant-effect signals

Before testing population-scale diploid representations, we asked whether the first-stage ZooGenome sequence encoder supplied biologically informative context for downstream genetic modelling. We first examined evolutionary organization. Across 144 species spanning 13 taxonomic classes, ZooGenome embeddings formed class-structured manifolds (**Fig. 2a**) and showed greater agreement with taxonomy than 6-mer frequency representations (**Extended Data Fig. 2a–c**). At the gene level, human-chicken one-to-one orthologues were also closer in embedding space than matched non-orthologues (median cosine distance, 0.0034 versus 0.0124; *P*<1×10^−300^), while embedding distance increased modestly as protein-sequence identity declined (Pearson’s *r*=-0.150; **Extended Data Fig. 2d, e**). We then asked whether this evolutionary organization translated into functional discrimination. ZooGenome had higher true-label silhouette coefficients than Nucleotide Transformer in 20 of 21 annotation tasks spanning coding, non-coding and regulatory regions in chicken, fish and human, with the largest gains for coding sequences and repeats (**Fig. 2b** and **Supplementary Table 5**). At CTCF-bound accessible loci, ZooGenome distinguished candidate sites that received similar scores when their sequences were matched to the canonical CTCF motif, with consistent examples across four species (**Fig. 2c**, **Extended Data Fig. 2f and Supplementary Figs. 2, 3**). Thus, ZooGenome captured evolutionary and local regulatory structure beyond k-mer frequency and motif scores alone.

**Figure 2.**
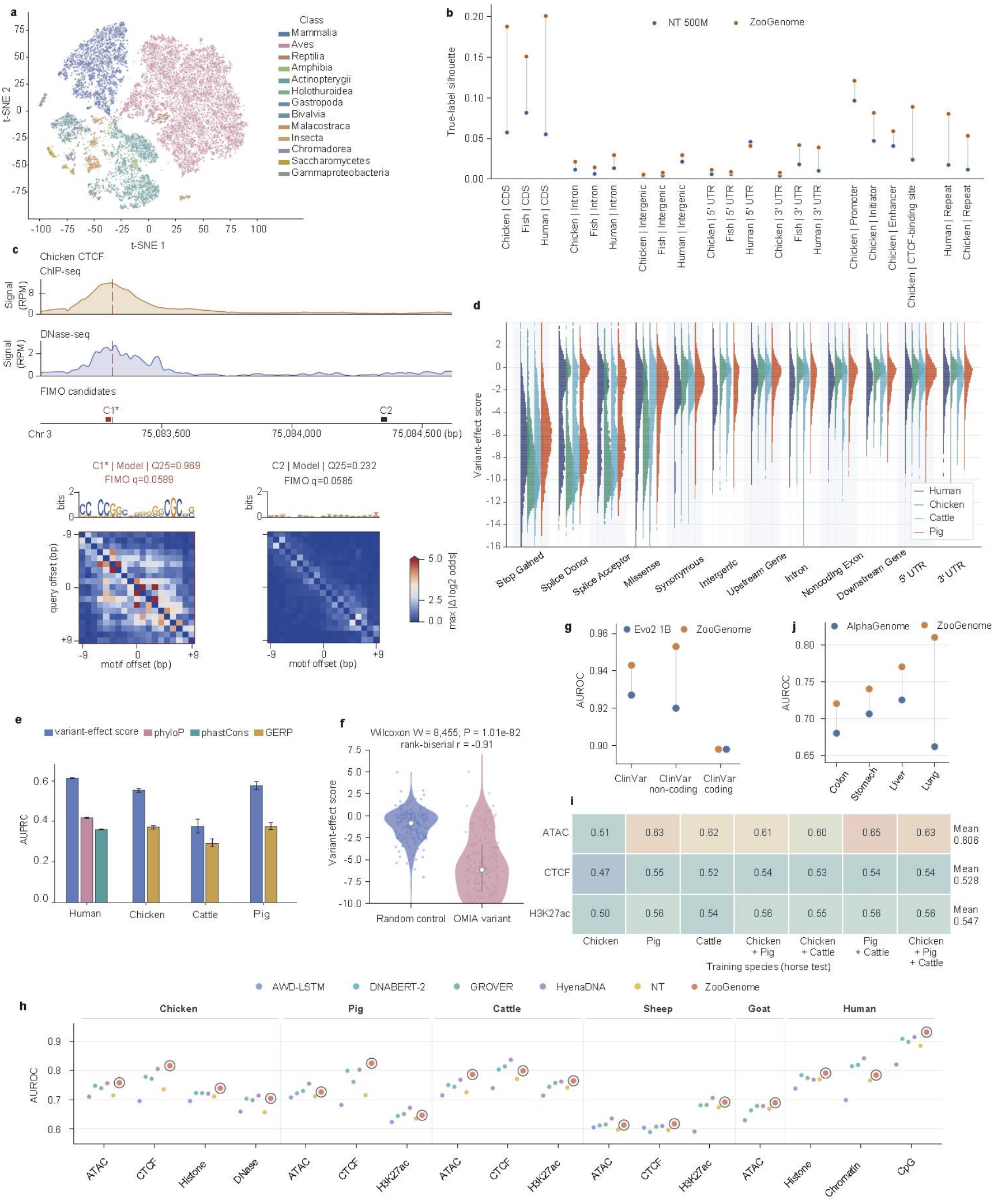
ZooGenome captures transferable regulatory and variant-effect information across species. **a**, t-SNE projection of ZooGenome embeddings from genomic windows in 144 species spanning 13 taxonomic classes. **b,** True-label silhouette coefficients for coding, non-coding and regulatory-region classification using Nucleotide Transformer (NT) or ZooGenome representations; lines join matched tasks. **c,** CTCF ChIP–seq and DNase-seq signals, motif candidates and model-derived nucleotide-dependency maps at a CTCF-bound accessible locus. Q25 is the 25th percentile of dependency strength across the motif; heatmap colour denotes the maximum absolute change in log2 odds. **d,** Allelic log-likelihood-ratio scores for in silico substitutions, grouped by predicted consequence and species. **e,** Area under the precision–recall curve (AUPRC) for predicted loss-of-function variant classification; error bars denote 95% confidence intervals. **f,** Scores for 600 Online Mendelian Inheritance in Animals variants and substitution-matched local controls. Dots denote variants, white circles means and bars interquartile ranges. *P* value is from a two-sided paired Wilcoxon signed-rank test. **g,** ClinVar AUROC for Evo 2 and ZooGenome, overall and for non-coding and coding variants. **h,** AUROC of frozen representations with a common linear head across 17 species–assay combinations derived from 278 epigenomic datasets; colours denote models and outlined points denote ZooGenome. **i,** Horse AUROC after training on the indicated source-species combinations, shown for chromatin accessibility, CTCF binding and H3K27ac. **j,** AUROC in four chicken tissues for direct transfer of AlphaGenome’s pretrained human–mouse head and the corresponding ZooGenome classifiers.

Finally, we asked whether ZooGenome representations supported regulatory prediction across assays and species. We benchmarked frozen representations with identical linear heads across 278 epigenomic datasets from six vertebrate species (**Extended Data Fig. 4a, b**). ZooGenome led 10 of 17 species–assay combinations and achieved a mean AUROC of 0.7463, whereas HyenaDNA^28^ led the remaining seven (**Fig. 2h**). Low-rank adaptation^29^ improved all 17 settings, increasing AUROC by a mean of 0.0512 over frozen linear probing (**Extended Data Fig. 4c, d**). Predictive signal was retained across four tissue datasets from an independent chicken population, with AUROCs of 0.60–0.68 (**Extended Data Fig. 4e**). ZooGenome representations also transferred to horse, achieving mean AUROCs of 0.6059 for ATAC-seq, 0.5474 for H3K27ac and 0.5276 for CTCF (**Extended Data Fig. 4f-k**). Transfer varied with the composition of the source species rather than increasing uniformly with the number of species included (**Fig. 2i**). Direct transfer of AlphaGenome^30^’s pretrained human–mouse head to four chicken ATAC-seq datasets also retained predictive signal, but yielded lower AUROC than ZooGenome in every tissue under the evaluated protocols (**Fig. 2j and Extended Data Fig. 4l**). These results show that ZooGenome encoded broadly reusable regulatory information that could be adapted across assays, populations and species, providing sequence context for the population-pretrained diploid model examined next.

### Sequence context and population pretraining jointly improve individual-level gene-expression prediction

We next asked whether population-scale diploid pretraining added predictive information beyond reference-sequence context and target-cohort supervision. After separately pretraining species-specific diploid encoders for chicken, cattle, pig and horse (**Methods**), we evaluated downstream expression prediction using matched genotype–transcriptome cohorts from chicken and cattle. We first used chicken to isolate the contribution of each model component. The chicken encoder was pretrained on 8,095 birds from the Global Chicken Reference Panel^17^ (**Supplementary Table 6**) and adapted for gene-expression prediction in a chicken advanced intercross line^31^. For each of 100 genes (**Supplementary Table 7**), models were trained on 239 individuals and evaluated on 59 diagnostic test individuals. The full model (A) combined the population-pretrained backbone, locus-matched ZooGenome reference-sequence embeddings and low-rank adaptation (LoRA)^29^. Controlled variants removed the reference embeddings (B), replaced the pretrained backbone in model B with an architecture-matched randomly initialized encoder while retaining LoRA (C), or kept the pretrained encoder frozen during expression training (D; **Fig. 3a**). We further compared directly supervised models receiving SNP one-hot encodings with (E) or without (F) fixed reference embeddings, and an Enformer-style model^9,16^ operating on personalized diploid sequences (G; **Fig. 3b, c**).

**Figure 3.**
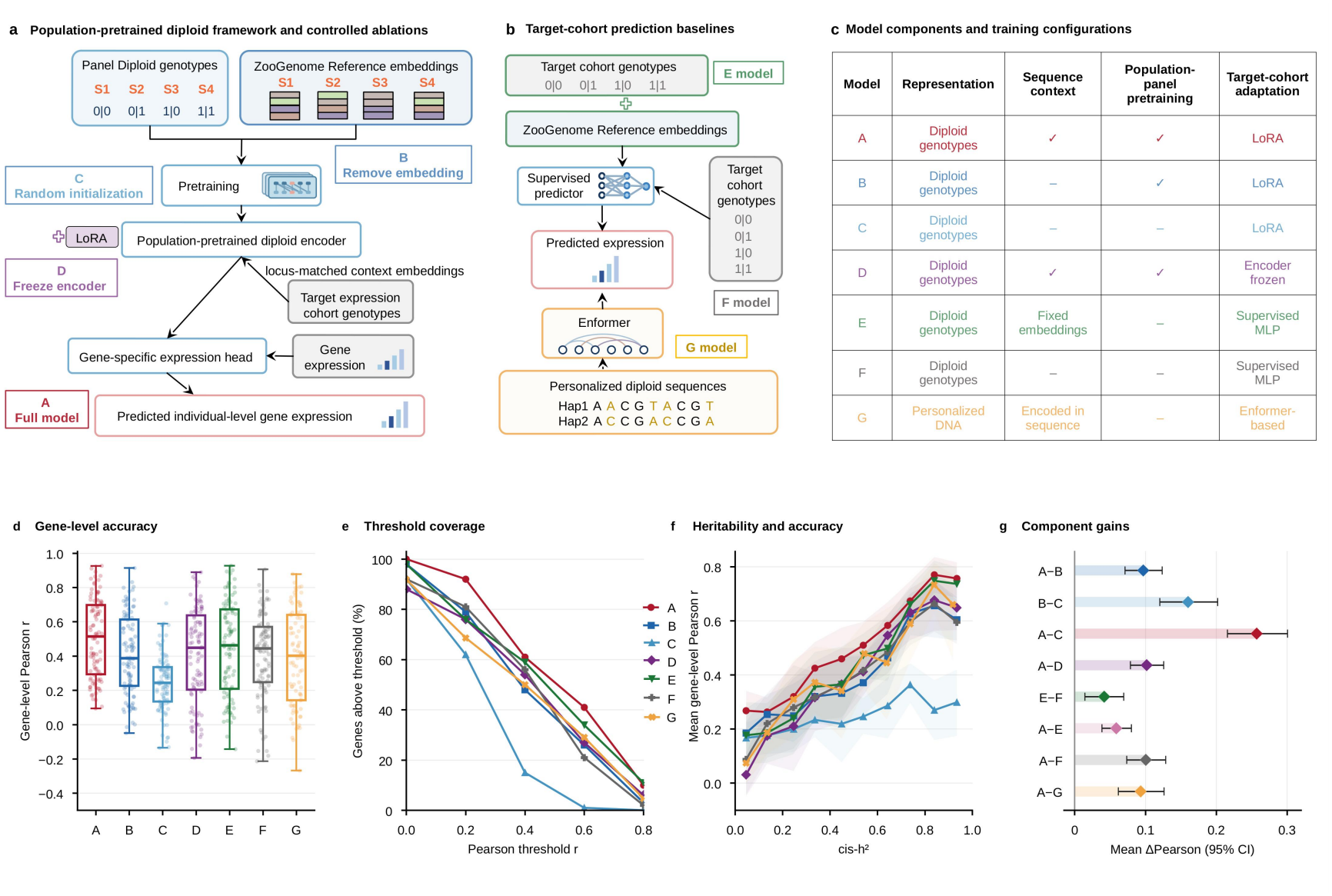
Cross-species sequence context and population pretraining jointly improve individual-level gene-expression prediction. a, Population-pretrained diploid framework and controlled ablations. Model A combines phased diploid genotypes, locus-matched ZooGenome reference embeddings, population-panel pretraining and low-rank adaptation (LoRA). Model B omits the reference embeddings; model C replaces B’s pretrained encoder with an architecture-matched randomly initialized encoder; and model D retains the embeddings and pretrained encoder but freezes the encoder during target-cohort training. **b,** Target-cohort baselines. Model E is directly supervised using diploid genotypes and fixed ZooGenome embeddings; model F is its genotype-only counterpart; and model G is an Enformer-style model operating on personalized diploid sequences^9,16^. **c,** Summary of input representation, sequence context, pretraining and target-cohort adaptation across models A–G. **d,** Gene-level prediction accuracy for 100 genes, measured by the Pearson correlation (*r*) between predicted and observed expression in held-out individuals. Points represent genes; boxes show medians and interquartile ranges, with whiskers extending to 1.5 times the interquartile range. **e,** Percentage of genes exceeding each Pearson-correlation threshold. **f,** Mean gene-level Pearson correlation across cis-heritability deciles; shaded bands indicate 95% confidence intervals. **g,** Paired model contrasts across genes. Points show mean Δ*r*, horizontal bars indicate 95% confidence intervals, and positive values favour the first model. For each gene, 239 individuals were used for training and 59 for evaluation, with identical evaluation sets across models. Population-panel pretraining and target-cohort data were kept separate.

Model A achieved the highest gene-level prediction accuracy, with a mean Pearson correlation of 0.503 and a median of 0.515 (**Fig. 3d**). Mean correlations decreased to 0.406 after removing reference embeddings (B), 0.246 after replacing the pretrained encoder with random initialization (C), and 0.401 when the pretrained encoder was frozen (D). The directly supervised models E and F achieved mean correlations of 0.444 and 0.403, respectively, whereas the personalized-sequence model G reached 0.387. Model A also predicted a larger proportion of genes above moderate and high accuracy thresholds (**Fig. 3e**). Its correlations exceeded 0.2, 0.4 and 0.6 for 92%, 61% and 41% of genes, respectively, compared with 76%, 59% and 34% for model E, the strongest directly supervised baseline. Prediction accuracy increased with estimated cis heritability across all models, but model A retained the highest mean accuracy across most heritability deciles, including the low-to-intermediate range in which directly supervised models were less effective (**Fig. 3f**).

Paired gene-level contrasts compared the specified model configurations (**Fig. 3g**). Reference embeddings increased mean Pearson correlation by 0.097 in the population-pretrained framework (A-B; 95% CI, 0.071-0.124), with positive effects for 77% of genes. Population pretraining produced a gain of 0.160 over random initialization (B-C; 95% CI, 0.120-0.202), benefiting 78% of genes, whereas LoRA adaptation improved accuracy by 0.102 relative to a frozen encoder (A-D; 95% CI, 0.079-0.126), benefiting 82% of genes. Reference embeddings also improved the directly supervised model (E-F; mean delta r = 0.042; 95% CI, 0.015-0.069; Holm-adjusted P = 0.033). Removing both sequence context and population pretraining produced the largest reduction (A-C; mean delta r = 0.257; 95% CI, 0.216-0.301). The full model further exceeded the strongest directly supervised baseline E by 0.059 (95% CI, 0.038-0.080; Holm-adjusted P = 2.0 × 10^−5^). In the comparison restricted to matched genes, the full model exceeded the personalized-sequence model G by 0.093 (95% CI, 0.062-0.126).

These comparisons reveal a conditional organization of the model gains rather than three independent additive effects. Population pretraining provided the largest matched improvement, sequence context showed a larger observed benefit within the pretrained framework than under direct supervision, and target-cohort adaptation was required to realize the predictive value of the pretrained representation. This coordinated transfer of evolutionary, population-level and cohort-specific information improved both mean accuracy and the breadth of predictable genes beyond direct genotype supervision and personalized-sequence modelling.

### ZooGenome improves expression prediction for genes with low cis heritability

Having established the contributions of sequence context and population pretraining (**Fig. 3**), we compared fine-tuned ZooGenome with an elastic net cis-expression predictor, a widely used model for constructing genetically predicted expression in transcriptome-wide association studies (TWAS)^13,14,32^. Across 15,531 eligible liver genes in a chicken advanced intercross line (AIL), elastic-net accuracy rose with estimated cis heritability (Spearman ρ = 0.847). We selected 600 genes spanning both measures (**Fig. 4a**). Among 210 genes with cis-h² < 0.2, mean Pearson r between predicted and observed expression was 0.288 for ZooGenome and 0.167 for elastic net. At cis-h² ≥ 0.6, the means were closer, at 0.662 and 0.695 across 132 genes (**Fig. 4b**).

**Figure 4.**
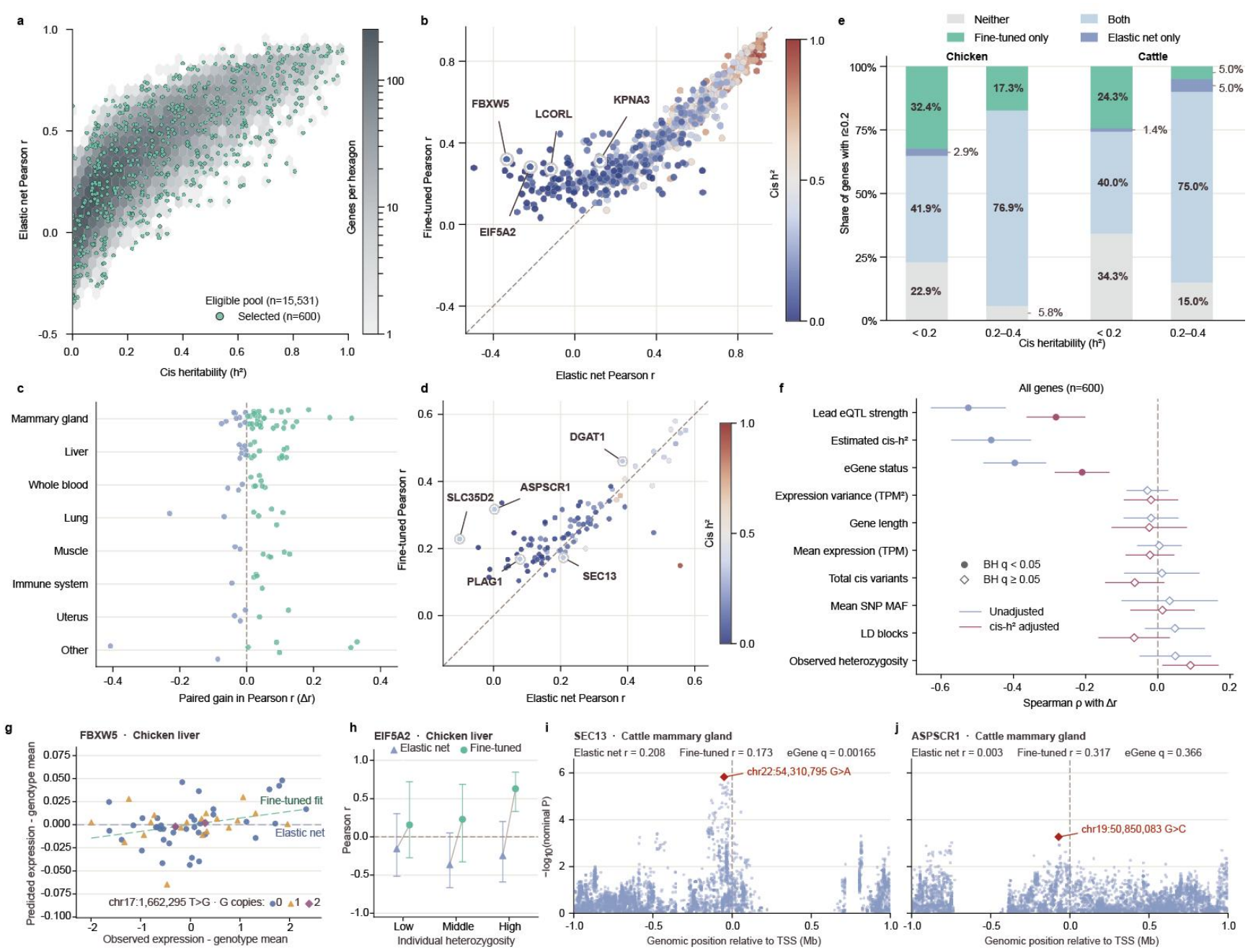
Comparison of ZooGenome and elastic-net expression prediction in chicken and cattle. **a**, Elastic-net accuracy at gene selection versus estimated cis heritability in chicken liver. Grey hexagons show counts of eligible genes (n = 15,531). Green dots mark the 600 selected genes. **b**, Gene-wise Pearson r between predicted and observed expression for both models. Each gene was scored in the same birds. Colour denotes cis heritability and the diagonal marks equal accuracy. **c**, Paired gain (Δr, ZooGenome minus elastic net) for 100 cattle genes across 13 tissues. Green and blue points mark positive and negative gains. The ‘Other’ category groups tissues represented by fewer than three genes. **d**, Gene-wise r for the cattle ZooGenome model and elastic net. Colours and the diagonal follow b. **e**, Percentage of genes in each cis-h² bin for which both models, either model alone or neither reached r ≥ 0.20. The cis-h² < 0.2 and 0.2 ≤ cis-h² < 0.4 bins contain 210 and 156 chicken genes and 70 and 20 cattle genes, respectively. **f**, Unadjusted (blue) and cis-h²-adjusted (magenta) Spearman correlations of gene features with Δr across 600 chicken genes. Lead eQTL strength is −log₁₀(P) for the strongest cis association. Bars show 95% chromosome-jackknife confidence intervals. Filled circles mark Benjamini–Hochberg q < 0.05 and open diamonds mark q ≥ 0.05. **g**, FBXW5 predictions versus observed expression after centring each within G-allele dosage groups at chr17:1,662,295 T>G. Symbols denote zero, one or two G copies (n = 38, 19 and 2). Lines show the ZooGenome fit and the centred elastic-net predictions. **h**, Pearson r for EIF5A2 by tertile of individual heterozygosity, the fraction of called common cis SNPs heterozygous in each bird (n = 20, 19 and 20). Bars show 95% percentile intervals from 5,000 paired within-tertile resamples of birds. **i,j**, Mammary-gland cis-eQTL associations for SEC13 (i) and ASPSCR1 (j) in 1,227 cattle. Points show −log₁₀(nominal P) by distance from the transcription start site. Red diamonds mark the lead SNPs. Gene-level q values account for testing across mammary-gland genes in the panel. We scored both models in the same 234 animals at these loci.

We next replicated this comparison in cattle (100 genes across 13 tissues). The mean gain was 0.053 among 70 low-heritability genes, with higher r for 54 (**Fig. 4c, d**). At r ≥ 0.20, ZooGenome increased the number of predictable low-heritability genes from 94 to 156 in chicken and from 29 to 45 in cattle (**Fig. 4e**).

Across the 600 chicken genes, the gain over elastic net (Δr) declined with cis heritability (Spearman ρ = −0.461). Lead cis-eQTL strength and eGene status, which also reflect additive effects, remained inversely associated with Δr after adjustment for cis heritability (partial Spearman ρ = −0.282 and −0.210, respectively, both q < 0.001, **Fig. 4f**). These population-level associations prompted us to examine whether ZooGenome captured predictive variation beyond the additive effects represented by individual cis variants. For *FBXW5*, elastic net retained one SNP, chr17:1,662,295 T>G. ZooGenome predicted expression differences among birds carrying the same G-allele dosage (r = 0.326 after within-group centering, **Fig. 4g**). At *EIF5A2*, the gain over elastic net increased across tertiles of local heterozygosity (**Fig. 4h**). In cattle mammary gland, *SEC13* had a significant cis-eQTL (egene q = 0.00165) and higher r with elastic net (0.208) than with ZooGenome (0.173). For *ASPSCR1* (egene q = 0.366), ZooGenome increased r from 0.003 to 0.317 (**Fig. 4i, j**).

Fine-tuned ZooGenome showed its clearest advantage over elastic net for genes with low estimated cis heritability. In chicken liver, a linear combination of local allele dosages already predicted expression well at high cis heritability, and the two models achieved similar mean accuracy. Among genes with low cis heritability, roughly one-third of those tested in chicken liver and one-quarter of those tested across cattle tissues reached the prediction threshold (r ≥ 0.20) with ZooGenome alone. Across both species, ZooGenome broadened the set of genes for which local genotypes could predict differences in expression among individuals.

### ZooGenome prioritizes cis variants with regulatory activity

To identify the cis variants contributing to individual expression predictions, we fitted a LightGBM surrogate^33^ to each fine-tuned gene model. We retained 517 of 600 genes with Pearson r ≥ 0.90 between surrogate and ZooGenome predictions. Each variant’s share (pᵢ) was its mean absolute SHAP value^34^ in those birds divided by the sum across all input variants for that gene (**Methods**). Among 889,990 gene-variant pairs with nonzero attribution, SHAP share (pᵢ) correlated positively with eQTL −log_10_(P) (Pearson r = 0.157, **Fig. 5a**). Of 142,802 significant cis-eQTL pairs in this subset, 6,030 (4.22%) reached pᵢ ≥ 0.5%, whereas 6,070 additional pairs reached this attribution threshold without meeting the eQTL cutoff. Of the 517 genes, 474 were cis-eGenes, including 389 with SuSiE credible sets^35^. SHAP share correlated positively with posterior inclusion probability (PIP) when both exceeded zero (129,939 pairs across 385 genes, Pearson r = 0.196, **Extended Data Fig. 5a**).

**Figure 5.**
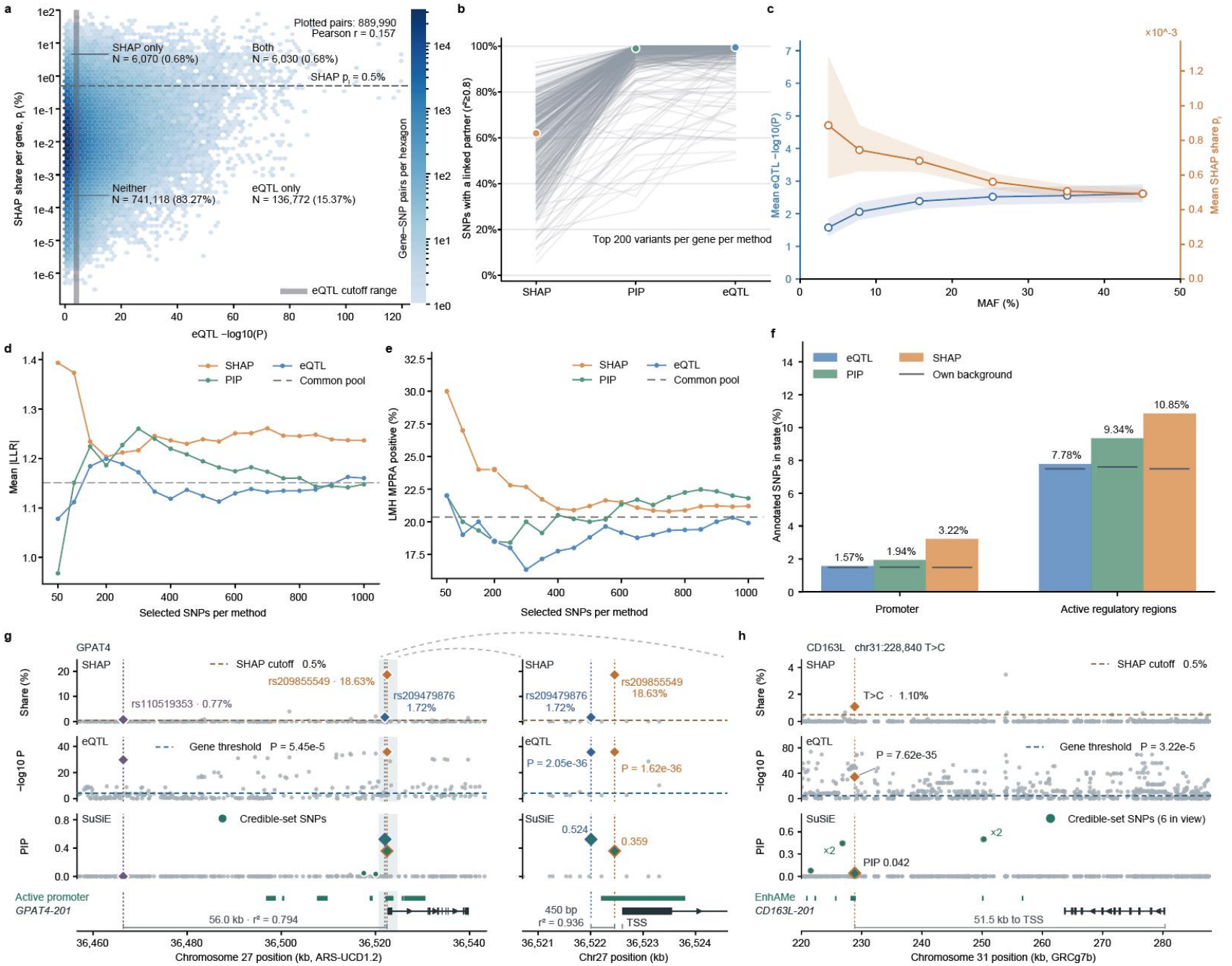
Prioritization of cis-regulatory variants by ZooGenome attribution. **a**, Within-gene SHAP share (pᵢ) versus cis-eQTL −log₁₀(P) for 889,990 pairs with pᵢ > 0. Colour denotes pairs per hexagon. The vertical axis shows pᵢ on a logarithmic scale. Pearson’s r for pᵢ and −log₁₀(P) is 0.157. The dashed line marks pᵢ = 0.5%. The grey band spans the gene-specific nominal P cutoffs applied to genes with q < 0.05. **b**, Percentage of each gene’s top 200 variants with a partner on the same list at dosage r² ≥ 0.8 in 298 advanced intercross line (AIL) chickens. Coloured dots mark medians. **c**, Mean eQTL −log₁₀(P) (blue, left) and mean pᵢ (orange, right) among pairs with nonzero attribution at each bin’s mean MAF. Shading gives 95% intervals from 3,000 bootstrap resamples of 1-Mb blocks defined by gene transcription start sites (TSSs). **d, e**, Mean |LLR| (d) and LMH MPRA-positive percentage (e) among the top 50–1,000 unique SNPs per method. The allelic log-likelihood ratio (LLR) is ln[P(ALT)/P(REF)], where P(ALT) and P(REF) are the sequence model’s probabilities for the alternate and reference alleles. Dashed lines mark the pool means for 3,888,330 jointly scored variants in d (1.15) and 16,296 assay-eligible variants in e (20.36%). **f**, Percentage of annotated candidates overlapping liver promoters (E1–E2) or active regulatory regions (promoters, E6–E9 enhancers and E11 ATAC islands). Bars show significant eQTL SNPs (n = 1,049,300), SuSiE credible-set members (n = 38,701) and variants with pᵢ ≥ 0.5% (n = 10,910). **g,h**, Regional SHAP, eQTL and PIP tracks at bovine *GPAT4* (g) and chicken *CD163L* (h). The *GPAT4* overview (left) marks the earlier array lead rs110519353 (ARS-BFGL-NGS-57448, chr27:36,466,414 C>T, purple), the CattleGTEx mammary eQTL lead rs209479876 (chr27:36,522,008 A>T, blue) and the promoter SNP rs209855549 (chr27:36,522,458 C>T, orange), 147 bp upstream of the TSS. The promoter zoom (right) shows the two proximal SNPs on the same vertical scales. Rulers give the distance and dosage r² to rs209855549. In h, the MPRA-positive variant chr31:228,840 T>C lies 51.5 kb from the *CD163L* TSS. Diamonds mark focal variants, green dots mark credible-set members and ×2 marks overlapping points in h. Lower tracks show the focal chromatin state and transcript in bovine mammary tissue (active promoter, ARS-UCD1.2) and chicken liver (medium enhancer, EnhAMe, GRCg7b).

Across all 389 genes, the median percentage of the top 200 variants in strong linkage disequilibrium with another on the same list (r² ≥ 0.8) was 62% for SHAP, 99% for PIP and 99.5% for eQTL (**Fig. 5b**). The fraction of matched pairs with zero attribution fell across all six minor allele frequency (MAF) bins (from 99.54% at 1–<5% to 81.61% at 40–50%, **Extended Data Fig. 5b**). Among pairs with pᵢ > 0, the lower-frequency bin had a smaller mean eQTL −log₁₀(P) (1.58 versus 2.61), a larger mean pᵢ (0.089% versus 0.049%) and a larger mean absolute eQTL coefficient (|β|, 0.265 versus 0.145, **Fig. 5c and Extended Data Fig. 5c**).

We next compared the rankings with sequence-based and experimental regulatory evidence. Absolute alternative-to-reference log-likelihood-ratio scores were generally highest among variants prioritized by SHAP (**Fig. 5d**). In a massively parallel reporter assay (MPRA) in chicken LMH cells, variants prioritized by SHAP or PIP tended to show allele-dependent activity more often than those selected by eQTL significance (**Fig. 5e**). Across 16,296 assayed variants, positive-to-negative mean score ratios were 1.39 for pᵢ, 1.22 for PIP and 1.04 for eQTL −log₁₀(P) (**Extended Data Fig. 5d–f**). Among annotated SHAP, PIP and eQTL candidates, 3.22%, 1.94% and 1.57%, respectively, overlapped liver promoters, and 10.85%, 9.34% and 7.78% overlapped active regulatory regions (**Fig. 5f, Extended Data Fig. 5g**). A 50K SNP array study linked rs110519353 to milk fat percentage at the bovine *GPAT4* locus^36^. Sequence-based fine-mapping subsequently identified rs209479876 and rs209855549 among four promoter candidates^37^. Tiplady et al.^38^ reported rs209855549 as the lead mammary *GPAT4* eQTL. This SNP lies in an active promoter 147 bp upstream of the transcription start site, and mammary H3K27ac reads at this site favoured C over T^39^ (209 versus 127, **Extended Data Fig. 5h**). The two promoter SNPs lie 450 bp apart and were in strong LD in our mammary cohort (r² = 0.936). Their marginal eQTL P values were nearly identical, and SuSiE gave the higher PIP to rs209479876 (0.524 versus 0.359 for rs209855549). SHAP assigned 0.77% of total *GPAT4* attribution to the array marker rs110519353 and 1.72% to rs209479876. It ranked rs209855549 first among 5,813 model SNPs, with 18.63% of total attribution, 10.8 times the share of its linked promoter neighbour (**Fig. 5g**). In a moderate chicken liver enhancer near *CD163L*, the MPRA-positive SNP chr31:228,840 T>C ranked 10th by SHAP, 646th by eQTL P and 17th by PIP (**Fig. 5h**). A second MPRA-positive SNP chr4:83,420,066 G>A in a strong enhancer near *ENSGALG00010016603* ranked 11th, joint 28th and joint 120th, respectively (**Extended Data Fig. 5j**). Motif scores favoured the alleles with more mammary H3K27ac reads or higher LMH reporter activity (**Extended Data Fig. 5h,i,k**).

At the operational threshold of pᵢ ≥ 0.5%, ZooGenome attribution retained 6,030 of 142,802 significant cis-eQTL gene-variant pairs with non-zero attribution, reducing this candidate space approximately 24-fold. At a matched ranking depth, ZooGenome candidates were also less LD-redundant. Independently of this threshold, MPRA-positive variants had 39% higher mean attribution than MPRA-negative variants, compared with differences of 22% for PIP and 4% for eQTL significance. Thus, ZooGenome narrowed the cis-eQTL candidate set and highlighted individual variants with orthogonal functional support complementing association and statistical fine-mapping.

### Local haplotypes condition predicted cis-regulatory effects

To test whether the predicted effect of a cis-regulatory substitution depended on local phased context, we perturbed each target allele in silico while retaining the remaining genotype of each animal. For each chromosome copy, we calculated a marginal REF-to-ALT effect, m, by averaging the two contrasts obtained under the alternative allelic states of the homologous copy. We then used ridge regression to relate these copy-specific effects to nearby alleles carried on the same haplotype (**Fig. 6a and Supplementary Methods**).

**Figure 6.**
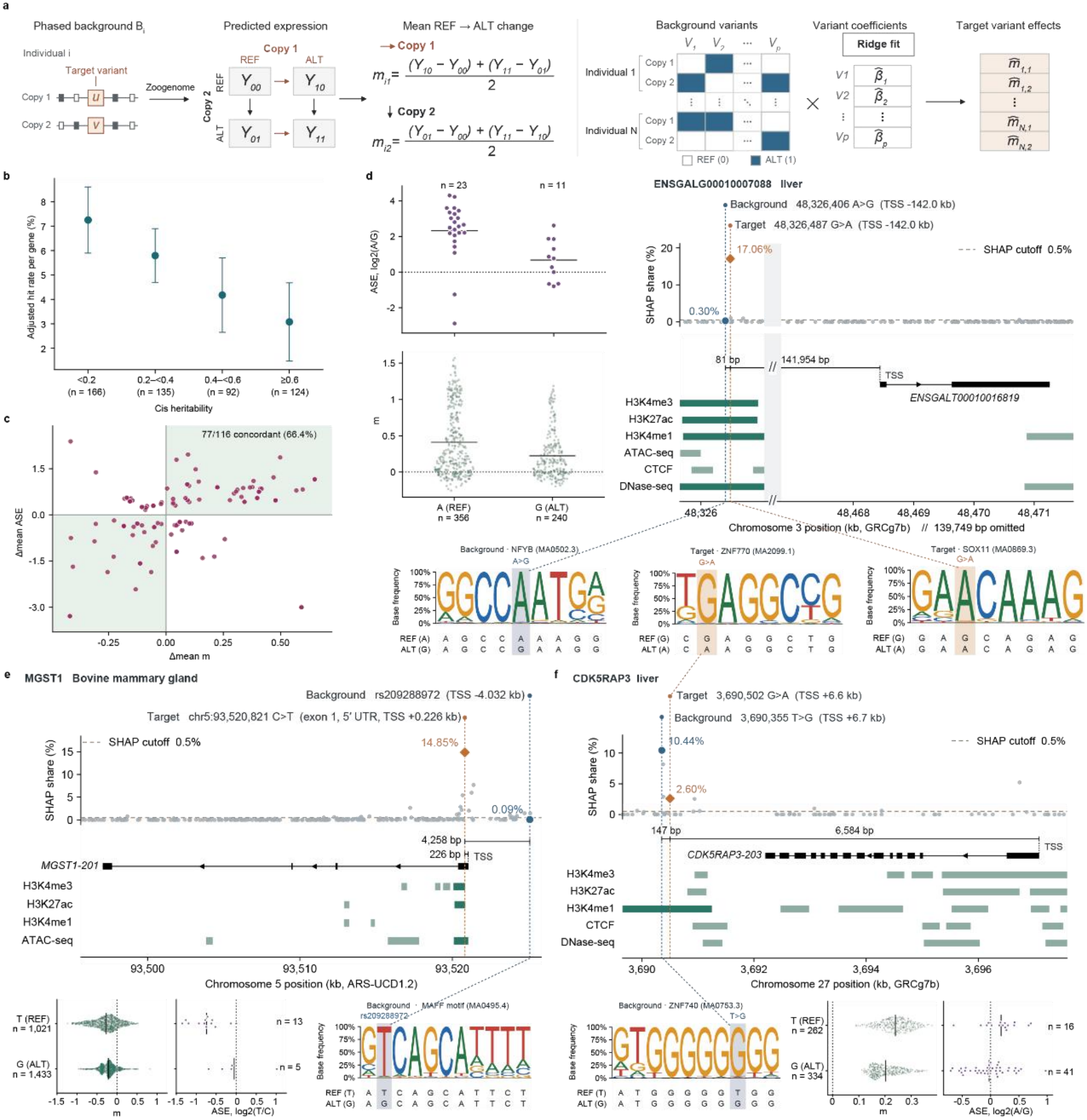
Haplotype dependence of predicted cis-regulatory effects in chicken and cattle. **a**, Left, Y_00_, Y_10_, Y_01_ and Y_11_ denote predicted expression for one animal’s four phased target genotypes, with 0 denoting REF and 1 denoting ALT. Each m averages the two REF-to-ALT contrasts for one copy. Right, for each target, ridge regression relates m to nearby alleles on the same copy, with a separate intercept for each copy position and a shared coefficient β per background variant. **b**, Adjusted percentage of targets per chicken liver gene with at least one stable background association, grouped by cis heritability. Labels give gene counts and bars show 95% confidence intervals. **c**, Background ALT/ALT minus REF/REF differences in mean predicted effect and mean ASE among chickens heterozygous at the target. Each bird contributes the mean of its two copy effects and an ASE value of log₂[(ALT-linked fragments + 0.5)/(REF-linked fragments + 0.5)] across informative exonic reporters. **d–f**, Within-gene SHAP shares, transcript models, chromatin peaks and predicted motif matches at three loci. Orange diamonds mark targets, blue circles mark background variants and dashed horizontal lines mark 0.5% SHAP share. Sequence logos show motif base frequencies, with the variant column shaded and the two allelic sequences below. Green points show one m per phased chromosome copy, in units of the training-set expression residual SD, grouped by the allele carried at the background site. Purple points show one ASE value per target-heterozygous animal, grouped by its homozygous background genotype. Black bars mark group means. **d**, Chicken liver *ENSGALG00010007088*. The target (chr3:48,326,487 G>A) and background (chr3:48,326,406 A>G) overlap predicted *SOX11* and *NFYB* motifs, respectively. **e**, Bovine mammary *MGST1*. The target (chr5:93,520,821 C>T) lies in the first-exon 5′ UTR, 226 bp downstream of the transcription start site. The background marker rs209288972 (chr5:93,525,079 T>G) overlaps a predicted *MAFF* motif. Mean log₂(T/C) was −0.74 in 13 T/T cows and −0.05 in five G/G cows. **f**, Chicken liver *CDK5RAP3*. The target (chr27:3,690,502 G>A) and background (chr27:3,690,355 T>G) share an H3K4me1 peak and overlap predicted *ZNF770* and *ZNF740* motifs, respectively.

The prediction gain at low cis heritability (**Fig. 4**) prompted us to ask whether a target allele’s predicted effect varied more often with local background in these genes. We examined 12,896 SHAP-prioritized targets in 517 chicken liver genes. Within genes, targets with higher SHAP ranks tended to have larger absolute perturbation effects (mean within-gene Spearman ρ = 0.10). Across genes, mean absolute SHAP attribution and mean absolute perturbation effect both increased with cis heritability (**Extended Data Fig. 6a**). At the fixed ridge cutoff (|β| ≥ 0.01), background associations were more readily detected for targets with larger perturbation effects. Among targets with mean |m| ≥ 0.030 expression SD, 76.3% had a background coefficient meeting the magnitude and bootstrap stability criteria, compared with 2.1% below this value (**Extended Data Fig. 6b**). The observed proportion of targets per gene meeting these criteria rose from 2.76% at cis-h² < 0.2 to 8.17% at cis-h² ≥ 0.6 (**Extended Data Fig. 6c**). The trend reversed after accounting for target effect magnitude, the numbers of eligible targets and local background patterns, target allele frequency and SHAP share. Adjusted rates were 7.25% and 3.08% in the same two groups (**Fig. 6b and Supplementary Methods**). Each 0.1 decrease in cis-h² corresponded to a 0.67 percentage-point increase in the adjusted rate (95% CI 0.29–1.05, P = 0.0011).

We next asked whether the allele favoured by the model also contributed more RNA in chicken liver. In birds heterozygous at the target, we pooled informative phased fragments across the gene’s exonic reporters. For each target, we compared the mean log₂(ALT/REF) expression ratio with the mean predicted effect across the same birds, averaging the two copy effects within each bird. Of 9,108 evaluable gene–target combinations, 718 had both mean effects distinguishable from zero by bootstrap intervals. Predicted and observed effects had the same sign for 492 of these targets (68.5%, **Extended Data Fig. 6d**). We then held the target genotype constant and compared birds homozygous for opposite background alleles. For 116 of 456 evaluable target–background pairs, both the between-group shift in mean predicted effect (Δm) and the shift in mean allelic expression (ΔASE) had intervals excluding zero. These shifts agreed in direction for 77 of the 116 pairs (66.4%, **Fig. 6c**).

At a chicken liver locus 142 kb upstream of the *ENSGALG00010007088* transcription start site, the target and background markers were 81 bp apart within a region marked by H3K27ac, H3K4me1, H3K4me3 and DNase accessibility (**Fig. 6d**). The target G>A variant contributed 17.06% of the gene’s SHAP attribution, whereas the background A>G marker contributed 0.30%. The target A allele strengthened a predicted *SOX11* motif match, whereas the background G allele weakened an *NFYB* match. The mean predicted A-versus-G target effect decreased from 0.41 expression residual SD on background-A haplotypes to 0.22 SD on background-G haplotypes. Consistently, mean log₂(A/G) ASE decreased from 2.33 in 23 A/A birds to 0.68 in 11 G/G birds (ΔASE = −1.65, 95% CI, −2.65 to −0.65).

Background markers with both low and high marginal attribution identified haplotypes with altered predicted target effects. At bovine *MGST1*, the 5′ UTR C>T target contributed 14.85% of within-gene SHAP attribution, whereas the milk-fat-associated marker rs209288972^40^, 4.26 kb upstream, contributed 0.09%. The predicted C-to-T effect was less negative on rs209288972-G haplotypes. Mammary-gland log₂(T/C) ASE shifted in the same direction, from −0.74 in 13 T/T cows to −0.05 in five G/G cows (ΔASE = +0.69; **Fig. 6e**). At chicken *CDK5RAP3*, by contrast, the background marker exceeded the target in attribution (10.44% versus 2.60%) and lay 147 bp away within the same H3K4me1-marked region (**Fig. 6f**). A similar high-background, low-target attribution pattern occurred at *CACNB1* (6.88% versus 0.71%; **Extended Data Fig. 6e,f**).

Across both species, background-associated coefficients were more frequent among targets with greater model attribution, and ASE shifted in the predicted direction for most evaluable pairs. ZooGenome therefore resolved a distribution of local haplotype-conditioned target effects rather than assigning each allele a single context-invariant effect.

## Discussion

Regulatory effects are commonly treated as fixed properties of alleles. Our results instead support a conditional view in which allelic effects are interpreted within phased diploid genomes. ZooGenome links evolutionary sequence context with population-specific patterns of phased variation, two sources of information that are usually modelled separately. This integration improved individual-level expression prediction and enabled tests of whether model-derived effects remain stable across genetic backgrounds. The advance is therefore not only predictive, but conceptual, shifting variant interpretation from assigning one score to an allele towards estimating its effect within a genome.

Animal populations provide more than an application of this framework to agricultural species. Evolutionarily divergent species, structured crosses, breed-diverse populations and access to trait-relevant tissues offer complementary settings for evaluating regulatory predictions across distinct genetic backgrounds^41–44^. These resources extend, rather than substitute for, the depth of human functional genomics by allowing the same framework to be examined across species, populations and biological contexts.

Sequence models and additive population models capture complementary regularities in genomic data^9,13–15,45^. Sequence models estimate local function and constraint from DNA, whereas additive models estimate marginal effects from observed cohorts. Our cross-species analyses show that sequence representations can transfer across vertebrates, although assay-dependent performance cautions against treating regulatory grammar as uniformly conserved. ZooGenome and the fitted additive baseline converged when strong additive cis signals already made expression predictable, whereas ZooGenome contributed most when those summaries were weak. This pattern does not by itself establish non-additivity, because low cis heritability can also reflect limited power, measurement error, rare or distal effects and environmental variance. The supported conclusion is narrower but important. After target-cohort adaptation, sequence-informed diploid representations retained cis-genetic information not captured by the fitted additive baseline. Population-panel pretraining may contribute by organizing phased genotype configurations before supervised adaptation. Evolutionary sequence information and within-species co-inheritance therefore provide complementary rather than interchangeable sources of predictive information.

Variant interpretation requires the same separation of evidence^46^. Model attribution quantifies contribution to a fitted prediction, eQTL mapping measures marginal population association, and fine-mapping distributes statistical support among correlated variants^35^. Chromatin annotations indicate regulatory potential^47^, whereas reporter assays test allelic sequence activity in a simplified experimental system^5,48–50^. Agreement among these measurements strengthens candidate prioritization^51^, but disagreement does not imply that one approach has failed. The lower linkage redundancy and greater functional enrichment of ZooGenome-ranked candidates therefore support prioritization rather than causal identification. Cross-background perturbations address a different question by testing whether a model-assigned target effect remains stable across observed genetic backgrounds. Their directional concordance with phased allele-specific expression provides endogenous support that these predictions are relevant to transcription in vivo. Together, these analyses move variant interpretation from ranking isolated alleles towards testable hypotheses about heterogeneity in their effects.

Several boundaries remain. SHAP values and in silico substitutions describe the fitted predictor, so differences across genetic backgrounds should be interpreted as testable hypotheses rather than single-variant causal effects^34,52^. Controlled ablations support a contribution from sequence context, but do not isolate every feature encoded by the reference embeddings. Generalization is currently established only for the populations, tissues and variant classes examined here. These boundaries define the scope of the present conclusions without altering the evidence that phased population context improves individual-level prediction.

Most variant-effect resources provide one score per allele. The present framework suggests a complementary form of regulatory map indexed by haplotype, diplotype, tissue and population. Such maps could identify where a regulatory prediction is likely to transfer across genetic backgrounds and prioritize informative allele–background combinations for functional experiments. In animal breeding, this approach could connect population panels to experimentally testable molecular hypotheses without assuming that a predicted effect is universally beneficial^17,19,41^. More broadly, interpreting an individual genome requires accounting not only for which alleles are present, but also for the phased genomic configurations in which they operate.

## Methods

### Multispecies genome resource

The source collection comprised reference genomes representing 850 species, corresponding to the Nucleotide Transformer multispecies corpus, which was originally assembled from NCBI RefSeq accessions^21,53^. An additional 161 species were included in the ZooGenome corpus. We focus on agricultural animals and prioritize species included in FAO’s World Watch List for Domestic Animal Diversity, though our dataset is not restricted to this list. The 161 additional species comprised 87 avian species, 30 mammalian species, 22 ray-finned fish species and 22 species representing ten additional taxonomic classes. The original and newly added genomes together form the 1,011–species reference collection, with aggregate species counts summarized in **Supplementary Table 1**.

### Reference panels and variant processing

Reference panels for chicken, pig, cattle and horse were obtained from the Global Chicken Reference Panel consortium (GCRP, http://farmrefpanel.com/GCRP/#/)^17^, the Pig Haplotype Reference Panel (PHARP, https://alphaindex.zju.edu.cn/PHARP/index.php)^18^, the CattleGTEx project (https://cattlegtex.kiz.ac.cn/Download)^19^ and the Global Horse Reference Panel consortium (GHRP, http://farmrefpanel.com/GHRP/#/), respectively. Variant physical positions were mapped to the GRCg7b (chicken), Sscrofa11.1 (pig), ARS-UCD1.2 (cattle) and EquCab3.0 (horse) reference assemblies, respectively. For the chicken panel, SNPs with a missing-genotype rate greater than 10% (F_MISSING > 0.1) or a minor-allele frequency below 1×10^−4^ (--min-af 0.0001) were excluded using BCFtools^54^, and the retained genotypes were phased using Beagle software^55^. Across all four species, only biallelic mutations were retained for downstream training and inference with different diploid models. The final datasets comprised 8,095 chickens from 242 breeds with 44.8 million SNPs, 17,260 cattle from 87 breeds with 4.32 million SNPs, and 1,744 horses from 89 breeds with 32.7 million SNPs and pigs with 58.1 million SNPs (locus-only embedding file).

### Epigenomic data collection and processing

We assembled tissue- or cell-type-resolved records from chicken, pig, cattle, sheep, goat^41,56^ and human, and assigned them to four non-overlapping categories: chromatin accessibility, CTCF binding, histone modification and DNA methylation. Human data were retrieved from https://github.com/frederikkemarin/BEND^57^.

Paired-end ATAC-seq reads were aligned to the reference genome with Bowtie2 v2.5.4^58^ (−X 2000). Properly paired alignments with mapping quality ≥25 were retained using SAMtools v1.22.1^54^, and PCR duplicates were removed with Picard MarkDuplicates v3.4.0. Tn5 insertion sites were shifted by +4 bp on the forward strand and −5 bp on the reverse strand. Peaks were called with MACS2 v2.2.9.1^59^ at P = 0.01 using --nomodel, --shift −75, --extsize 150, --keep-dup all and --call-summits. Single-end CTCF and H3K27ac ChIP-seq reads were aligned with BWA-MEM v0.7.19-r1273^60^ to the reference genome; alignments were filtered at mapping quality ≥25, duplicates were removed, fragment lengths were estimated with phantompeakqualtools, and MACS2 was run at P = 0.01 with --nomodel, --shift 0, --keep-dup 1 and sample-specific --extsize.

For each species and assay, peak intervals were converted to 512-bp windows centered on their midpoints using the Basset-derived preprocessing strategy adopted in the BEND benchmark^57,61^. Windows overlapping by at least 200 bp were greedily merged while retaining a 512-bp length. Each resulting window received a binary tissue-label vector; labels from merged tissues were combined to generate multilabel annotations.

### Individual-level genotype–expression datasets

We analyzed three chicken datasets with matched genotype and transcriptomic data at the individual level, comprising 1586 individuals in total: an advanced intercross line (AIL; *n*=298)^31^, a white-feather broiler cohort (*n*=710) and a yellow-feather broiler cohort (*n*=578). Sequencing reads were aligned to the reference genome using the bwa mem implementation^60^ in the Sentieon Genomic Analysis Platform. Within each cohort, the resulting BAM files were subjected to single-sample variant calling using the Sentieon Haplotyper module with --emit_mode gvcf, followed by joint genotyping across samples using Sentieon GVCFtyper. SNPs were extracted from the jointly genotyped variant sets using SelectVariants in GATK v4.2.2.0 (--select-type-to-include SNP). Hard filtering was performed using VariantFiltration with the following expression: QD < 2.0 || FS > 60.0 || MQ < 40.0 || MQRankSum < −12.5 || ReadPosRankSum < −8.0 || SOR > 3.0. Only biallelic SNPs represented in the Global Chicken Reference Panel (GCRP) were retained. The cohort-level VCF files were subsequently merged using BCFtools^54^, yielding 13,617,373 SNPs for downstream model training and evaluation.

### DNA Model architecture

ZooGenome uses an encoder-only Transformer to represent genomic sequences at single-nucleotide resolution. The 1,011-species collection contains approximately 412.35 billion nucleotides. Input bases (A, T, C, G and N) are assigned character-level tokens and mapped to learned embeddings. The approximately 1-billion-parameter encoder comprises 24 Transformer layers with a hidden dimension of 2,048, an intermediate feed-forward dimension of 5,461 and 32 attention heads. Rotary positional embeddings with dynamic NTK scaling encode token positions, and the backbone uses GEGLU feed-forward activations and normalization layers. The maximum input context is 8,192 nucleotides.

The backbone includes a Groove Fusion Module (GFM), Sliding Multi-Window Attention (SMWA) and a Gated Reverse Complement module (GRC). GFM applies one-dimensional convolutions with kernel widths of 3, 5 and 7 nucleotides to the input representations and combines the GELU-activated convolution outputs. In the Transformer stack, SMWA assigns attention heads to sliding windows of 128, 512, 2,048 or 8,192 nucleotide positions. Attention is evaluated within the assigned window, after which head outputs are concatenated and linearly projected. For each input fragment, its reverse complement is constructed using A-T and C-G base-pairing rules. Both orientations pass through the same sequence encoder. The reverse-complement representation is restored to the forward coordinate order and integrated with the forward representation by GRC using a learned gating transformation. The fused token representations are passed to the language-modelling head during pretraining.

### DNA model pretraining

Contiguous intervals of length L were sampled from the assembled genomic sequences to form training examples, with L limited to the 8,192-position model context. The input strand and its reverse complement were generated from each interval and processed with shared encoder parameters. The character-level input representation preserves one token per nucleotide throughout the sampled interval. ZooGenome was pretrained with a BERT-style masked nucleotide prediction objective^62^. In each sampled sequence, 15% of positions were selected as prediction targets. Of these positions, 80% were replaced by a masking token, 10% by a randomly sampled nucleotide token and 10% were left unchanged. The language-modelling head converted encoder outputs into probabilities over the nucleotide alphabet. Cross-entropy losses were summed over the selected positions. Pretraining followed a staged, evolution-aware curriculum in which prokaryotic sequence training preceded sampling from the expanded multispecies corpus; sequence context was adjusted by stage without exceeding the specified model context. The 1-billion-parameter, 8,192-nucleotide configuration used a learning rate of 3 × 10⁻⁴. The implementation used mixed-precision computation with BF16 model parameters and FP32 gradient accumulation. Sequence sampling, architectural definitions and pretraining implementation are further described in **Supplementary Methods**.

### Evolutionary and functional representations

We compared frozen ZooGenome embeddings with overlapping 6-mer frequencies for 8,192-bp sequences from 144 species across 13 taxonomic classes. Encoder outputs were pooled for 7,011 human–chicken one-to-one orthologues and 7,011 matched non-orthologous pairs. Cosine-distance distributions were compared by two-sided Mann–Whitney U-test, and Pearson correlation related distance to protein-sequence identity. In 21 annotation tasks, ZooGenome and Nucleotide Transformer^21^ representations were identifier-aligned, standardized and evaluated on identical records using silhouette, Calinski–Harabasz and Davies–Bouldin indices.

### CTCF dependency analysis

CTCF-bound accessible regions were intersections of CTCF ChIP–seq and accessibility peaks from human GM12878 cells and chicken, cattle and pig spleen, using ENCODE and FAANG resources^41,63^. The 19-bp JASPAR motif MA0139.1 was detected with FIMO^64,65^. Successive masking generated conditional probabilities, entropy, information content and sequence logos. Each motif position was replaced by its three alternatives; changes in log₂ odds at other positions were strand-aligned and averaged.

### Allelic scoring and variant evaluation

For each SNV, ZooGenome estimated alternative- and reference-allele probabilities in the same masked context, defining variant effect score = ln[P(ALT)/P(REF)]. More-negative scores indicated lower model support for the alternative allele relative to the reference allele, consistent with stronger predicted constraint on the alternative allele. Codon analyses averaged variant effect score across three substitutions per retained site in human, chicken, cattle and pig transcripts. Saturation mutagenesis enumerated all substitutions in one gene-rich 1-Mb interval per species. Biallelic SNVs from gnomAD v4.1, PHARP v5 and chicken and cattle panels^17–19,66^ were independently annotated by VEP and SnpEff within coding sequence or splice boundaries^67,68^. Variant effect score was compared with phyloP, phastCons or species-matched GERP scores^22–24^. We paired 600 OMIA^25^ biallelic SNVs with local controls sharing the substitution type. Paired differences used a two-sided Wilcoxon signed-rank test and 5,000 bootstrap resamples; AUROC and AUPRC used variant effect score. ClinVar variants provided a zero-shot comparison with Evo 2^26,27^.

### Epigenomic prediction and transfer

Models received 512-bp sequences. Positives had experimental peaks or signal; negatives lacked signal under source controls. Aggregated representations were passed to independent sigmoid heads, with unobserved targets masked from binary cross-entropy. Frozen AWD-LSTM^69^, DNABERT-2^70^, GROVER^71^, HyenaDNA^28^, Nucleotide Transformer^21^ and ZooGenome encoders were compared across 17 species–assay tasks using linear heads. Matched-task adaptation used low-rank adaptation^29^, updating W′ = W + BA while freezing W. Performance was summarized by target-specific AUROC and macro-AUROC. For transfer, chicken, pig and cattle formed seven non-empty source combinations and horse was held out. Analyses used aligned tissues for ATAC–seq, CTCF and H3K27ac. A chicken cohort was tested without retraining or threshold changes. AlphaGenome^30^ was run on 1-Mb windows with species set to HOMO_SAPIENS; mean signal over each 512-bp chicken ATAC–seq peak was tested against open/closed labels. Tissue-specific mean-signal thresholds defined precision, recall and F1. Dataset and implementation details are provided in **Supplementary Methods**.

### Seven-model comparison of individual-level gene-expression prediction

The population-pretrained strategies used a 40-million-parameter genotype backbone pretrained on Global Chicken Reference Panel^17^ chickens without target-cohort expression labels. Expression was normalized and inverse-normal transformed; covariate regression was fitted on the training individuals, applied to both partitions. Phased diploid states were represented as ordered categorical SNP tokens, with locus-matched ZooGenome reference embeddings supplied where specified. Model A combined the pretrained backbone, reference embeddings and a gene-specific regression head; backbone weights remained fixed while low-rank adaptation (LoRA; rank 8, scaling 16)^29^ and the head were optimized. Model B omitted reference embeddings. Model C also omitted these embeddings and replaced the pretrained weights with a fixed, architecture-matched random initialization, while retaining LoRA and head training. Model D retained the pretrained backbone and reference embeddings but used a frozen-feature regression probe without LoRA. Directly supervised model E applied a locus-wise multilayer perceptron to SNP one-hot encodings concatenated with projected reference embeddings; model F applied a multilayer perceptron to SNP one-hot encodings. Model G used an Enformer-based predictor^9,16^ with averaged one-hot representations of the two reconstructed haplotypes and joint adaptation of the sequence backbone and expression head. E and F differed in network structure as well as reference input. Detailed rules and analyses are described in **Supplementary Methods**.

### RNA-seq data processing

Paired-end 100 bp reads were subjected to quality control and filtering using fastp (v1.0.1)^72^ and aligned to the chicken GRCg7b reference genome using STAR (v2.7.11b)^73^ with the parameters --chimSegmentMin 10 --twopassMode Basic --twopass1readsN -1 --outFilterMismatchNoverLmax 0.03 --alignIntronMin 20 --alignSJoverhangMin 8 --sjdbOverhang 99. Samples were retained if the unique mapping rate exceeded 60%, the number of uniquely mapped reads exceeded 15 million, and the rRNA rate was below 20%. Gene-level read counts were quantified using featureCounts from Subread (v2.0.7)^74^. Expression levels were also calculated as transcripts per million (TPM). Within each tissue, genes were retained if raw read counts ≥6 and TPM ≥0.1 were each observed in at least 20% of samples and in no fewer than 10 samples. Trimmed mean of M-values (TMM) normalization factors were calculated using edgeR (v3.40.2)^75^, followed by a rank-based inverse normal transformation of TMM-normalized counts per million across samples for each gene. The resulting values were used as phenotypes for eQTL mapping.

### Cis-eQTL mapping

Cis-eQTL mapping was performed using OmiGA (v1.1.4)^76^. Covariate preparation included specifying sex and sampling stage as categorical covariates (--dcovar-name), automatically selecting principal components (--dprop-pc-covar 0.001), and removing collinear covariates using an absolute correlation threshold of 0.95 (--rm-collinear-covar 0.95). Associations between gene expression and variants within ±1 Mb of each gene’s transcription start site were tested using an additive linear mixed model (--mode cis --cis-window 1000000 --qtl-map-model a+A). Multiple testing within each gene was addressed using the aggregated Cauchy association test^77^ (ACAT; --multiple-testing acat), and variant-level nominal P-value thresholds were calculated using --calcu-variant-threshold. Genes with a gene-level false discovery rate (FDR) <0.05 were defined as eGenes. Fine-mapping was performed separately for each tissue using the sum of single effects (SuSiE) model^35^ implemented in tensorQTL (v1.0.10; --mode cis_susie)^78^. Fine-mapping was restricted to eGenes. Variants within ±1 Mb of each gene’s transcription start site were included (--window 1000000), allowing up to 10 nonzero effects per gene (--max_effects 10).

### TWAS-inspired gene expression prediction

For each gene, we fitted an additive elastic-net model^32^ using “enet_path” in scikit-learn^79^. We encoded cis-SNPs within ±1 Mb of the transcription start site as allele dosages of 0, 1 or 2 and retained SNPs with a call rate ≥98% and minor allele frequency ≥5%. We used ordinary least squares to adjust TMM-normalized, inverse-normal-transformed expression for covariates. The elastic net predicted the standardized expression residuals from SNP dosages. Within each cross-validation fold, we estimated covariate effects, residual scaling, and parameters for dosage imputation and standardization using the training individuals.

We fixed the elastic-net mixing parameter “l1_ratio” at 0.5 and tuned the penalty by fivefold cross-validation within the training set. We evaluated 50 logarithmically spaced penalties from the fold-specific λ_max_ to 10^−3^ λ_max_ adding 17 values down to 10^−4^ λ_max_ if the weakest penalty was selected. For the paired comparisons with ZooGenome in chicken and cattle, we selected the fraction that maximized the mean signed Pearson correlation between predicted and observed expression residuals across all five folds. We refitted each model on the full training set at the selected penalty fraction and evaluated gene-wise prediction accuracy using Pearson’s r in the held-out individuals.

### Massively parallel reporter assay (MPRA)

Massively parallel reporter assay (MPRA) libraries were generated using a modified published protocol^48^. For the comparison of ZooGenome attribution, cis-eQTL significance and SuSiE posterior inclusion probabilities, we analysed MPRA data from chicken LMH cells for 16,296 SNPs. These SNPs were represented by 32,592 allele-specific oligonucleotides, each comprising a 199-bp candidate sequence flanked by two 15-bp adapters (229 bp in total). Reference (REF) and alternative (ALT) constructs for each variant had identical sequence contexts except at the tested nucleotide. Random barcodes were introduced by PCR, and products were Gibson-assembled into pMPRAv3:Δluc:ΔxbaI and electroporated into NEB 10-beta cells, targeting 80-100 barcodes per oligonucleotide. Paired-end 150-bp sequencing linked barcodes supported by ≥10 reads to oligonucleotides after alignment and quality filtering. The plasmid library was digested with *Asi*SI and Gibson-assembled with a minimal promoter (minP)–green fluorescent protein (GFP) reporter cassette. Bacterial transformations yielded 8.6×10⁷-3.3×10⁸ colony-forming units.

Libraries were electroporated into DF-1 and LMH cells, followed by isolation of cellular DNA and total RNA. RNA was treated with TURBO DNase, and GFP transcripts were enriched with three biotinylated GFP-specific probes before reverse transcription. Barcode regions from DNA and cDNA were amplified, indexed and sequenced using Illumina single-end 50-bp reads. Reads were matched to the barcode reference and summed by oligonucleotide. Regulatory activity and allelic effects were estimated using DESeq2 negative-binomial generalized linear models^80^. Active expression-modulating variants (emVars) required mean normalized DNA and RNA counts ≥10 for both REF and ALT alleles. They additionally required significant positive regulatory activity for at least one allele and a Benjamini–Hochberg-adjusted^81^ allelic-effect FDR <0.01 within the activity-qualified testing set.

### Model interpretability analysis using SHAP

Gene-specific LightGBM (v4.6.0)^33^ surrogate models were constructed for genes using all input SNP genotype states (0, 1, 2, and 3) as categorical features and the corresponding LLM-predicted expression values as targets. Hyperparameters were selected from 20 candidate configurations by three-fold cross-validation within the training set, using the lowest mean root mean squared error (RMSE). Training was limited to 2,000 boosting rounds per fold, with early stopping after 50 rounds without improvement. Each final model was refitted on all training samples using the selected configuration and the median optimal number of boosting rounds across the three folds.

Signed SHAP values were calculated for all SNPs using TreeExplainer from SHAP (v0.48.0)^34,82^, with feature_perturbation=“tree_path_dependent” and model_output=“raw“. Additivity was verified by confirming that the baseline value plus the sum of SNP SHAP values reproduced the surrogate prediction. For each SNP, mean |SHAP| was calculated across the original validation samples and used for SNP ranking and subsequent selection.

### Genotype in silico perturbation

For gene models with Pearson r ≥ 0.90 between surrogate and LLM predictions in the validation set, each SNP’s attribution share (pᵢ) was calculated as its mean absolute SHAP value divided by the sum of these values across all input SNPs for that gene. Selecting SNPs with pᵢ ≥ 0.5% yielded 12,896 primary gene–SNP pairs in the chicken liver cohort. Single-site genotype perturbations were performed for each selected SNP across all individuals by replacing the observed genotype state with each of the other three states, and other SNP states and sample context were held fixed. Genotype effects at each selected SNP were quantified as differences in predicted expression among the four states, using the same gene-specific LLM checkpoint and inference settings.

### Allele-specific expression

Allele-specific expression (ASE) was quantified in chicken (*Gallus gallus*, GRCg7b, Ensembl release 112) and cattle (*Bos taurus*, ARS-UCD1.2, Ensembl release 108) using pre-phased population genotype panels. For paired-end RNA-seq data—comprising the chicken cohort and a small local subset of cattle mammary samples—sample-specific biallelic heterozygous variants were supplied to STAR (v2.7.11b) for two-pass alignment (--twopassMode Basic, --outSAMmapqUnique 255) with WASP allele-swapping^83^ (--waspOutputMode SAMtag). RNA-to-DNA sample identity was verified against matched genotype panels, retaining one record per unique DNA identity cluster. Because chicken libraries were uniformly reverse-stranded, samples required ≥80% reverse-oriented fragments and were counted in reverse-stranded mode; cattle datasets included unstranded and mixed-protocol public libraries and were therefore processed in unstranded mode without strand-fraction filtering.

Fragment-level counts were generated with Python/pysam (v0.23.3) from primary, uniquely mapped (MAPQ = 255, NH = 1), concordantly paired alignments. To avoid allele-biased duplicate removal, coordinate deduplication (collapsing pairs with identical library and ordered unclipped 5′ endpoints and strands via a seeded SHA-256 read-name hash) preceded WASP, base-quality and allele filtering. At phased biallelic exonic variant reporters unambiguously assigned to the target gene, fragments were counted at most once per reporter (and per gene after discarding phase-conflicting fragments), requiring both mates to pass WASP (vW = 1), base quality ≥20 and declared reference/alternate bases. For the remaining multi-tissue cattle cohorts lacking local FASTQs, site-level counts (GATK ASEReadCounter format) were extracted from the published cattle ASE atlas (Zenodo record 14383043)^84,85^, restricted to Ensembl 108 single-gene exons and deduplicated by DNA identity.

Across both species, observations with total allelic depth ≥20 were oriented to the alternate versus reference haplotype of each focal variant using population phasing and quantified as log_2_[(*c*_ALT_ + 0.5)/(*c*_REF_ + 0.5)].

### Statistics

Gene-expression prediction accuracy was quantified using Pearson correlation, and classification performance was evaluated using the area under the receiver operating characteristic curve (AUROC) or the area under the precision–recall curve (AUPRC). Associations were assessed using Pearson or Spearman correlation. Distance distributions for orthologous and non-orthologous gene pairs were compared using two-sided Mann–Whitney U-tests, whereas paired OMIA variant scores and gene-level differences in model performance were evaluated using two-sided Wilcoxon signed-rank tests. Confidence intervals for gene-feature correlations were estimated using a chromosome-level jackknife, and the corresponding correlation tests were adjusted using the Benjamini–Hochberg procedure^81^, with q < 0.05 considered statistically significant. Bootstrap analyses resampled variant–control pairs, animals, genes or 1-Mb genomic blocks, preserving the relevant pairing structure; 95% confidence intervals were estimated using the percentile method. Cis-eQTL analyses used ACAT^77^ to aggregate association evidence within genes, with eGenes defined at a gene-level false discovery rate below 0.05. MPRA allelic effects were estimated using DESeq2 negative-binomial models^80^, with statistical significance defined at a Benjamini–Hochberg-adjusted false discovery rate below 0.01 within the set of variants meeting the regulatory-activity criteria. Ridge regression coefficient thresholds were treated as operational effect-size cutoffs, and their influence was assessed through sensitivity analyses. Allele-specific expression (ASE) comparisons used one observation per animal, and directional concordance was summarized across evaluable target–background variant pairs.

---

**Extended Data Figure 1.**
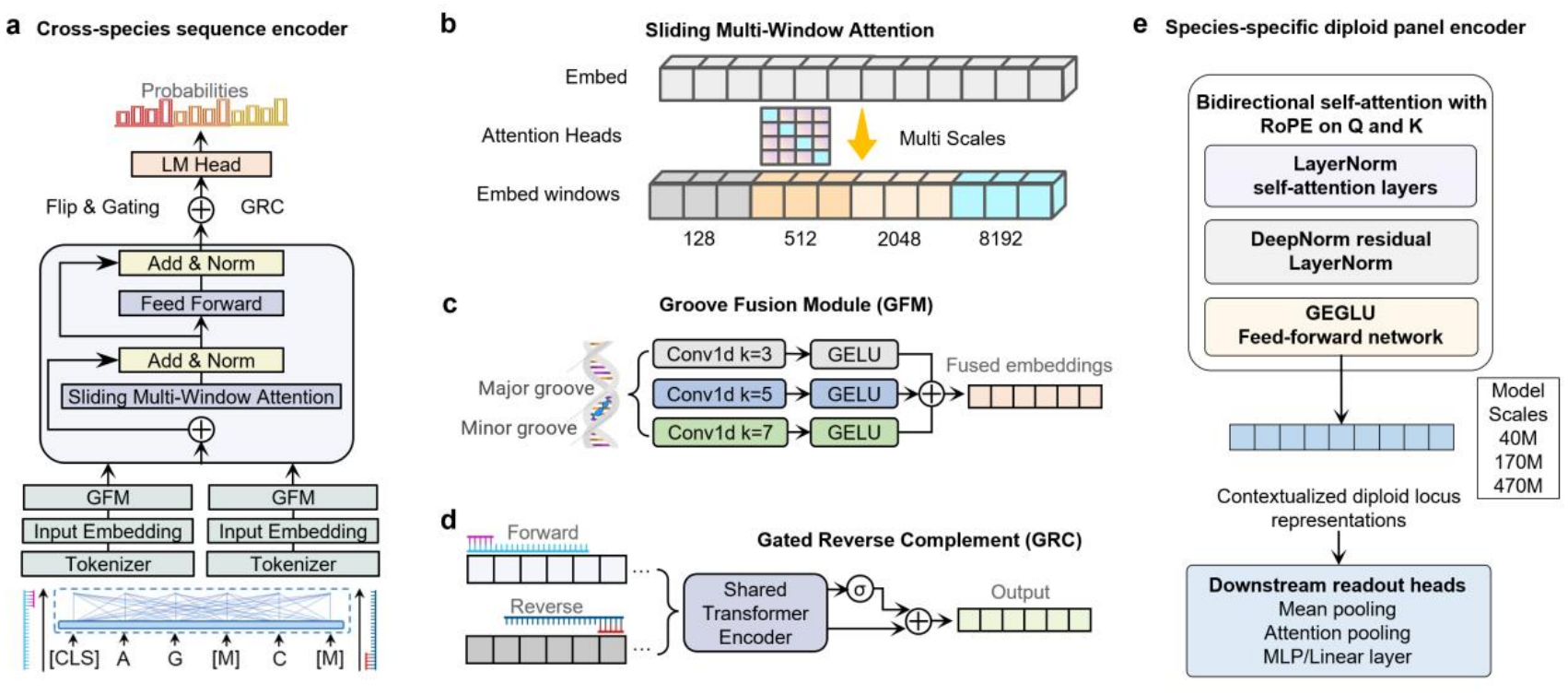
Architectures of the ZooGenome sequence and species-specific diploid panel encoders. a, Overall architecture of the cross-species ZooGenome sequence encoder. Forward and reverse-complement DNA sequences are tokenized and embedded before being processed by the Groove Fusion Module (GFM) and shared Transformer blocks. Gated Reverse-Complement integration (GRC) combines the two strand-specific representations, and the language-model head produces nucleotide probabilities for masked-sequence pretraining. **b,** Sliding Multi-Window Attention, in which attention heads operate across receptive fields of 128, 512, 2,048 and 8,192 nucleotides to integrate sequence information at multiple scales. **c,** GFM, which applies parallel one-dimensional convolutional kernels of sizes 3, 5 and 7, followed by Gaussian error linear unit (GELU) activation, and fuses the resulting local sequence representations. **d,** GRC, which processes forward and reverse-complement representations through a shared encoder and combines the aligned outputs using a learned gating function. **e,** Architecture of the species-specific diploid panel encoder. The model uses bidirectional self-attention with rotary positional embeddings (RoPE) applied to query and key representations, DeepNorm residual connections, layer normalization and gated GELU (GEGLU) feed-forward blocks. The encoder produces contextualized diploid locus representations at three model scales containing approximately 40 million, 170 million and 470 million parameters. Locus-level outputs are subsequently aggregated using mean pooling, attention pooling or learned multilayer-perceptron and linear readout heads.

**Extended Data Figure 2.**
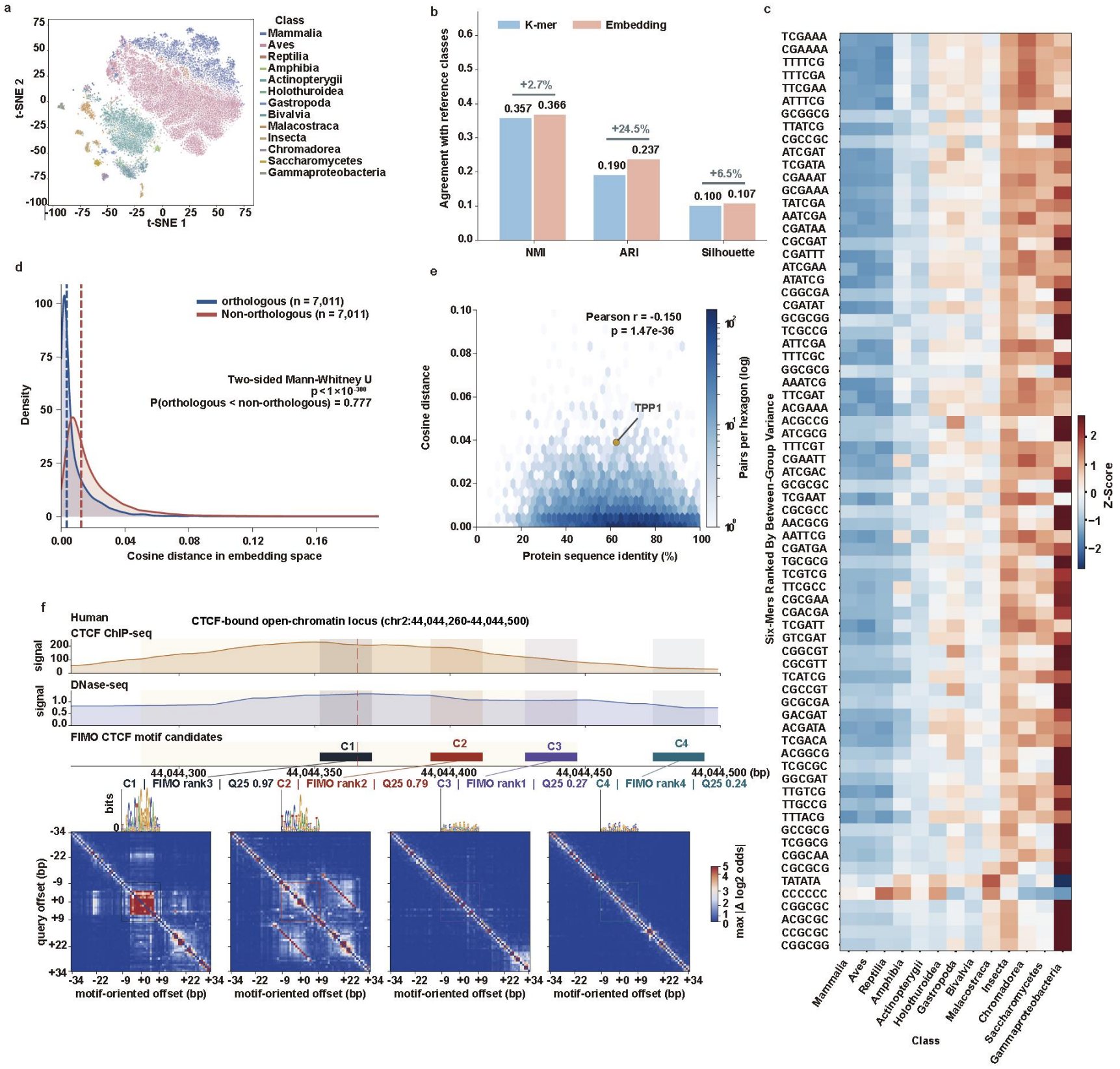
Evolutionary and regulatory structure of ZooGenome sequence representations. **a**, t-SNE projection of 6-mer-frequency representations for the genomic windows shown in Fig. 2a, coloured by taxonomic class. **b,** Normalized mutual information, adjusted Rand index and true-label silhouette coefficients for 6-mer-frequency and ZooGenome representations. **c,** Standardized abundance of the most taxonomically discriminative 6-mers across 13 classes; rows are ranked by between-class variance. **d,** Cosine-distance distributions for 7,011 human–chicken one-to-one orthologues and 7,011 matched non-orthologous gene pairs. Dashed lines indicate medians. P value is from a two-sided Mann–Whitney U-test; the probability that an orthologous pair has a smaller distance than a non-orthologous pair is shown. **e,** Relationship between cosine embedding distance and protein-sequence identity for the 7,011 orthologues. Colour denotes the number of gene pairs per hexagonal bin; labelled points are selected examples. **f,** CTCF ChIP–seq and DNase-seq signals, four motif candidates, sequence logos and nucleotide-dependency maps at a human CTCF-bound accessible locus. Q25 is the 25th percentile of dependency strength across each motif; heatmap colour denotes the maximum absolute change in log2 odds.

**Extended Data Figure 3.**
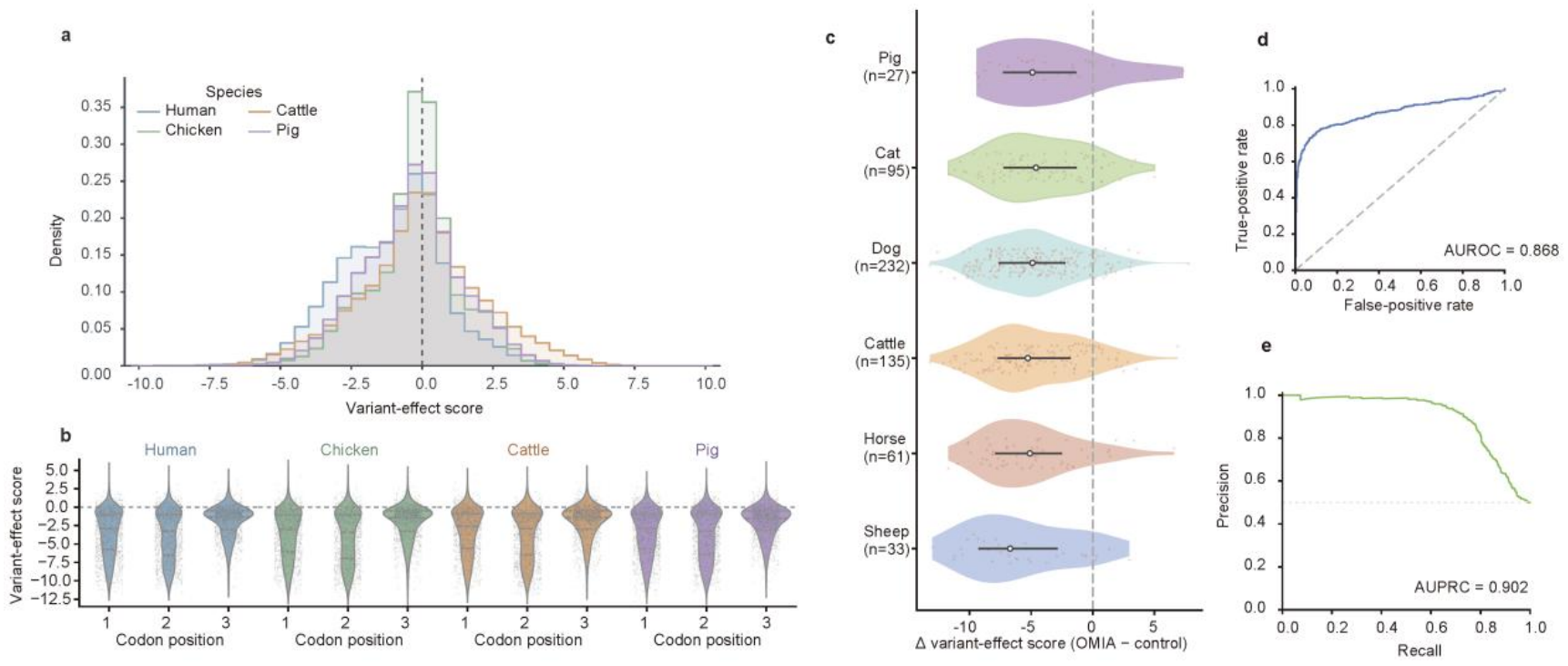
Cross-species properties of the allelic log-likelihood-ratio score. a, Distributions for single-nucleotide substitutions in human, chicken, cattle and pig. The dashed line marks zero. **b,** Score distributions for substitutions at codon positions 1–3 in each species. **c,** Paired score differences between Online Mendelian Inheritance in Animals variants and substitution-matched local controls, stratified by species. Dots denote matched pairs; white circles means and horizontal bars interquartile ranges; the dashed line marks no difference. Sample sizes are shown beside species labels. **d-e,** Receiver-operating-characteristic (d) and precision–recall (e) curves distinguishing 600 curated variants from their matched controls; the areas under the curves are indicated.

**Extended Data Figure 4.**
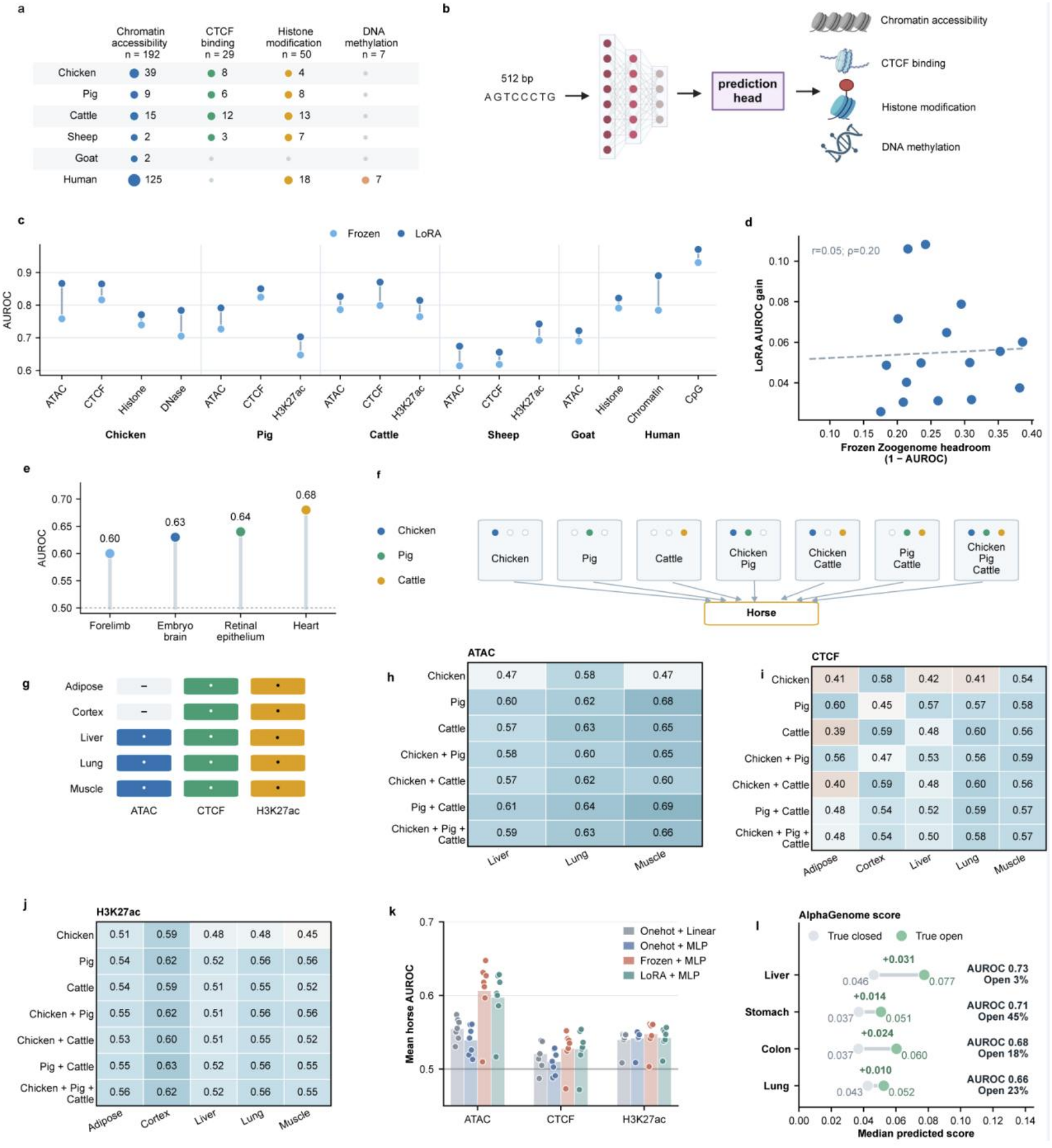
Adaptation and cross-species transfer of regulatory sequence representations. a, Distribution of 278 epigenomic datasets across six vertebrate species and four assay classes. Circle area denotes dataset number; column totals are shown. **b,** Regulatory-prediction framework in which representations of 512-bp windows are supplied to separate task-specific prediction heads for chromatin accessibility, CTCF binding, histone modifications or DNA methylation. **c,** AUROC before and after low-rank adaptation (LoRA) across 17 species–assay combinations. Light and dark points denote frozen and LoRA-adapted representations; lines join matched settings. **d,** Correlation between frozen-model headroom (1 − AUROC) and LoRA AUROC gain (Pearson’s r = 0.05; Spearman’s ρ = 0.20). Points denote species–assay combinations. **e,** ZooGenome AUROC in four tissues from an independent chicken population. Lines extend from chance performance (AUROC = 0.5) to observed values. **f,** Horse-transfer design using models trained on chicken, pig, cattle or their indicated combinations. **g,** Availability of horse assay–tissue datasets; dots indicate available datasets and dashes unavailable combinations. **h–j,** Horse AUROC after training on the indicated source species for chromatin accessibility (h), CTCF binding (i) and H3K27ac (j). Columns denote horse tissues; cells show AUROC values. **k,** Mean horse AUROC for each assay under linear, multilayer-perceptron, frozen and LoRA adaptation settings. Bars show means and points denote tissues. **l,** AlphaGenome scores for experimentally closed and open chromatin regions in four chicken tissues after direct transfer of its pretrained head. Points denote class medians; AUROC and the proportion of open regions are shown.

**Extended Data Figure 5.**
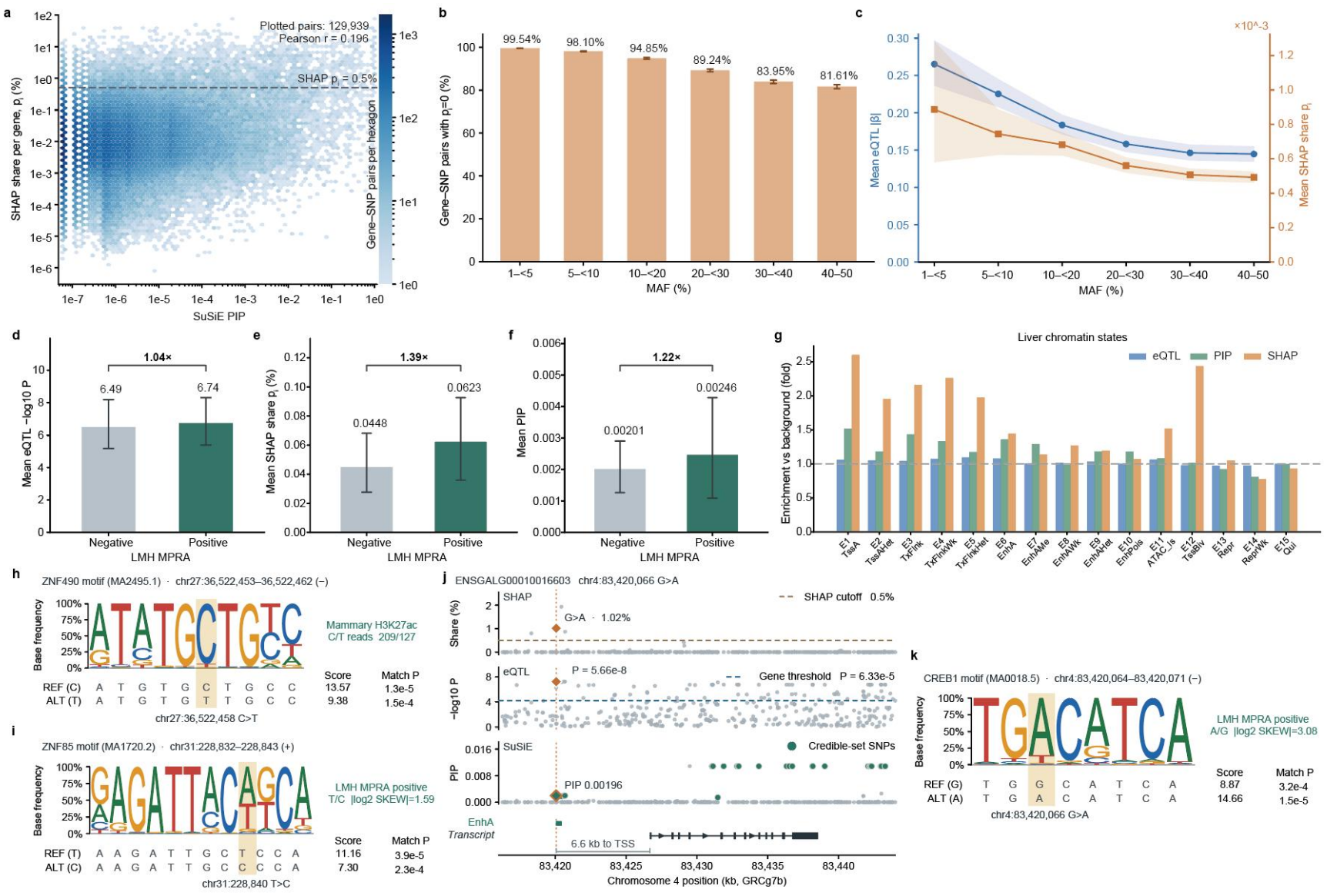
Fine-mapping probabilities, allele frequency and functional annotations of cis variants in chicken liver and at the bovine *GPAT4* locus. **a**, Within-gene SHAP share (pᵢ) versus marginal SuSiE posterior inclusion probability (PIP). Both axes and the hexagon colour scale are logarithmic. The dashed line marks pᵢ = 0.5%. Pearson’s r for pᵢ and PIP is 0.196. **b**, Percentage of matched gene–variant pairs with pᵢ = 0 in each minor allele frequency (MAF) bin in the chicken advanced intercross line (AIL), across 9,505,640 pairs from 517 genes. **c**, Mean absolute additive eQTL coefficient (|β|, blue, left) and mean pᵢ (orange, right) in the same MAF bins, restricted to pairs with pᵢ > 0. The coefficient measures the estimated per-allele change in normalized liver expression. Error bars in b and shading in c give 95% percentile intervals from 3,000 bootstrap resamples of 1-Mb blocks defined by gene TSS. **d–f**, Mean eQTL −log₁₀(P) (d), SHAP share pᵢ in percent (e) and PIP (f) for 12,978 MPRA-negative and 3,318 MPRA-positive variants in LMH cells. Brackets give the positive-to-negative ratios of means. Error bars give 95% percentile intervals for the means from 1,000 bootstrap resamples of 1-Mb blocks defined by variant position. **g**, Enrichment across 15 liver chromatin states. Each bar gives the fraction of annotated candidates in a state divided by the fraction of that method’s annotated background variants in the same state, using the sets in Fig. 5f. The dashed line marks equal proportions. **h,i,k**, Sequence logos for predicted matches to *ZNF490* (MA2495.1) at bovine *GPAT4* (h), *ZNF85* (MA1720.2) at chicken *CD163L* (i), and *CREB1* (MA0018.5) at chicken *ENSGALG00010016603* (k). FIMO scores and nominal match P values are given for both alleles at the same position and strand. In h, mammary H3K27ac ChIP–seq yielded 209 reads carrying C and 127 carrying T (Ghoreishifar et al.^39^, Supplementary Table S3). In i and k, the labels give the absolute log₂ ratio of DNA-normalized LMH reporter activity (T over C, 1.59 in i, and A over G, 3.08 in k). **j**, Regional SHAP, eQTL and PIP tracks for chr4:83,420,066 G>A. The variant lies in a strong chicken liver enhancer (EnhA), 6.6 kb from the *ENSGALG00010016603* TSS (GRCg7b).

**Extended Data Figure 6.**
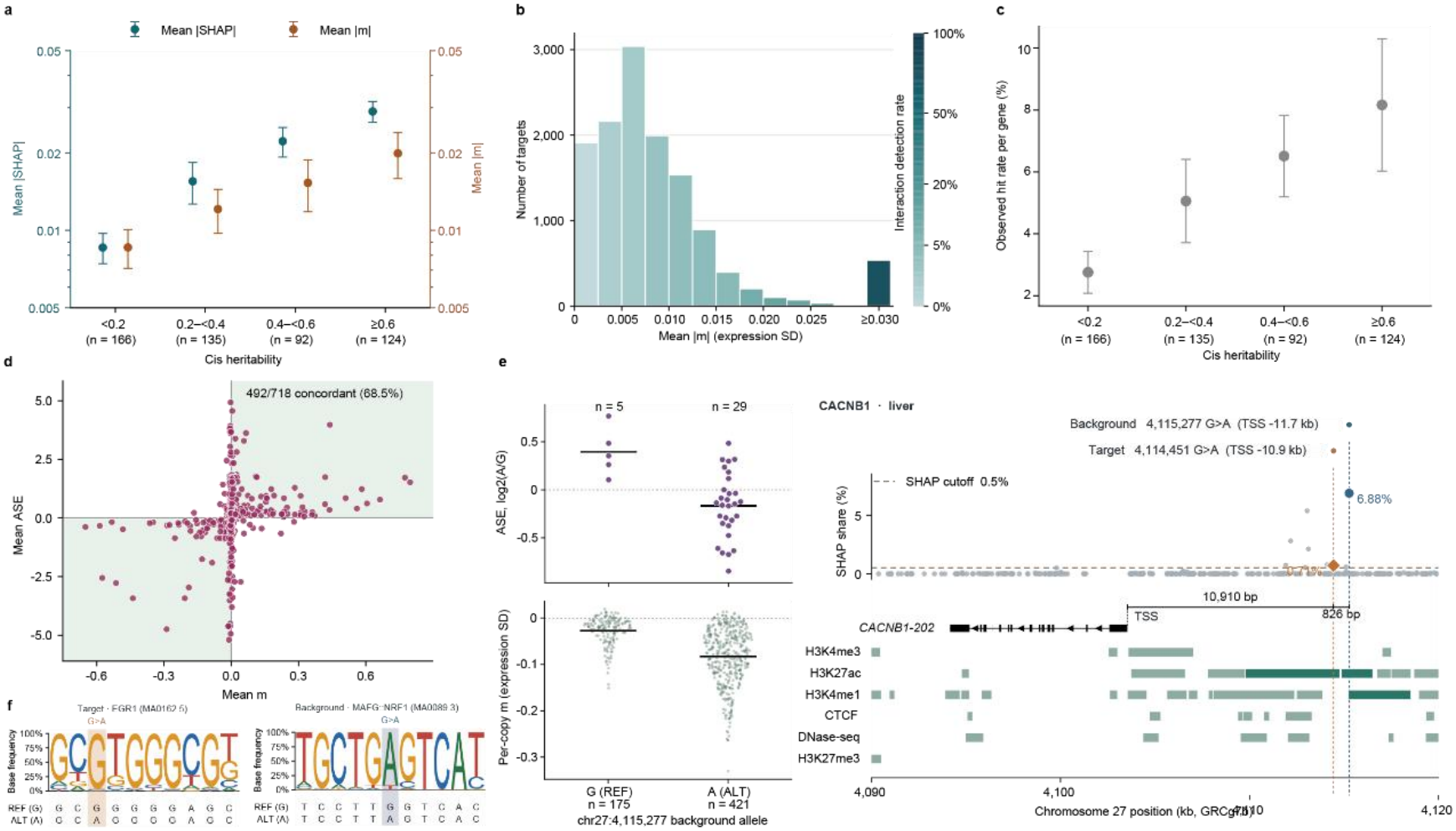
Target effect size, cis heritability and allele-specific expression in chicken liver, with a locus example at *CACNB1*. **a**, Mean absolute SHAP attribution and perturbation effect by cis heritability for 12,896 targets with ≥0.5% within-gene SHAP share. Within each heritability bin, points give the arithmetic mean of the per-gene target averages on logarithmic axes. **b**, Distribution of mean |m| for the 12,894 targets with an estimable background coefficient. Bar height gives the target count and colour gives the percentage meeting the ridge criterion, grouped by cis heritability. The last bin includes all targets with mean |m| ≥ 0.030 SD. **c**, Observed per-gene percentage of targets meeting in the same criterion. Error bars in a and c are 95% confidence intervals clustered by chromosome. **d**, Mean predicted effect and mean ASE across the same target-heterozygous birds in chicken liver. Each point is a target and shaded quadrants indicate agreement in sign. **e**, Two chicken liver variants 826 bp apart upstream of *CACNB1* (GRCg7b). The target (chr27:4,114,451 G>A, orange diamond) and background (chr27:4,115,277 G>A, blue circle) both overlap H3K27ac peaks. The dashed line marks 0.5% within-gene SHAP share. Green points show per-copy m for 175 G and 421 A background haplotypes. Purple points show target log₂(A/G) in five G/G and 29 A/A birds, all heterozygous at the target. Black bars mark group means. **f**, Sequence logos for predicted *EGR1* and *MAFG::NRF1* matches at the *CACNB1* target and background variants, respectively. Shading marks the variant position, with REF and ALT sequences below.

